# Preserved sustained attention and salience network recruitment during tonic mechanical pain

**DOI:** 10.64898/2026.12.15.774332

**Authors:** Eoin M Kelleher, Danielle Hewitt, Anushka Irani, Vishvarani Wanigasekera, Sijia Zhao, Sanjay G. Manohar, Andrew Segerdahl, Shuangyi Tong, Sarah Schreiber, Ben Seymour

## Abstract

Pain characteristically interrupts attention, yet performance on cognitive tasks is often preserved during pain, raising the question of how the brain achieves this. Using task-based fMRI, we examined sustained attention during tonic mechanical pain in healthy adults. Forty-three participants (42 with fMRI) completed an adapted Number Vigilance Test (go/no-go) during alternating blocks of tonic high-force mechanical stimulation of the finger (High Force) and low-force tactile control (Low Force), rating pain, fatigue, and motivation after each block. The pain manipulation was robust (mean pain intensity 4.96 vs 0.96/10), yet test performance was preserved: sensitivity, accuracy, reaction time, and reaction-time variability did not differ between conditions, block-to-block fluctuations in pain intensity were unrelated to performance, and pain did not alter trial-level speed–accuracy coupling. Whole-brain fMRI analysis identified a significant Correct > Incorrect × High Force > Low Force interaction in the right anterior insula (aIN), dorsal anterior cingulate cortex (dACC), and right supramarginal gyrus, indicating that the difference in activation between correct and incorrect trials was greater during pain. Region-of-interest analyses found that recruitment of the right aIN and dACC under pain was specific to correct responses. Greater dACC recruitment was associated with preserved motivation (r=0.50) and smaller increases in fatigue, but not with performance metrics or pain intensity. These findings suggest that sustained attention is maintained during tonic pain through compensatory recruitment of the salience network, with the dACC supporting the motivation to remain engaged. Thus, we identify a candidate mechanism whose failure may contribute to cognitive dysfunction in chronic pain.

**Summary:** Healthy adults maintained sustained attention during tonic mechanical pain. Compensatory anterior insula and cingulate recruitment during correct performance was associated with preserved motivation.

## Introduction

Pain reliably interrupts ongoing cognition, capturing attention and disrupting performance on concurrent tasks[10; 17]. A complementary perspective views pain as a motivational control signal that redirects behaviour away from harm, with its access to attention determined by its predictive and threat value in the current behavioural context[34]. The cognitive consequences of pain are clinically significant: cognitive difficulties, including executive impairment, are among the most common complaints in chronic pain[4; 24; 27]. The interruptive effect of pain is, however, neither unitary nor universal. Phasic experimental pain disrupts some cognitive operations, notably attentional switching and divided attention, while leaving others comparatively preserved[23]. Interference also grows with cognitive demand: the greater the working-memory load, the larger the disruption[5]. Susceptibility also varies across individuals: pain catastrophising amplifies attentional interference[7] and prolongs disengagement from pain-related cues[41]. Neuroimaging suggests the relationship between pain and cognition is bidirectional and, importantly, that behaviour alone may not reveal it. Seminowicz and colleagues found that task-related brain activity remained robust during concurrent electrical pain, with the degree of neural modulation depending on individual behavioural strategies[31; 33]. Conversely, cognitive engagement modulates pain itself: demanding tasks reduce perceived pain and attenuate activation in pain-processing regions while engaging circuitry implicated in top-down modulation[2; 26; 40]. Yet these studies leave an important question unaddressed: when performance is maintained during pain, does the brain actively upregulate control resources to achieve this, and at what cost to the individual, for example in effort, fatigue, or motivation?

Two convergent theoretical accounts identify the same candidate neural circuitry for performance compensation during pain. Within the motivational-control account[34], sustained pain imposes a motivational as well as an attentional cost, and interference arises as decision conflict between pain-driven escape and task engagement. The dorsal anterior cingulate cortex (dACC), which integrates pain, negative affect, and cognitive control[35] and computes the expected value of exerting control[11; 36], is well placed to arbitrate this conflict. In parallel, network accounts identify the anterior insula (aIN) and dACC as core salience-network nodes that detect behaviourally relevant events and coordinate network switching, with the right aIN as its outflow hub[21; 22; 30; 37]. Both regions are reliably activated by nociceptive input[38; 43], making the salience network the natural substrate for arbitrating between competing pain and task demands. Most of this evidence, however, derives from phasic stimuli lasting seconds. Tonic pain, which persists over minutes and may better approximate clinical musculoskeletal and inflammatory states, engages distinct neural architecture[15; 20]. Sustained attention is a particularly relevant cognitive domain here, as it imposes continuous demands over a timescale matching tonic pain itself[13]. To our knowledge, the neural mechanisms supporting sustained attention during tonic pain have not previously been examined with task-based fMRI.

We asked whether, and how, the brain supports sustained attention during tonic mechanical pain in healthy adults. Because the behavioural evidence from experimental pain is mixed while cognitive complaints in clinical pain are clear, we did not specify a directional behavioural hypothesis. Instead, we characterised the effect of tonic mechanical pain on sustained-attention performance, and tested the neural hypothesis that task performance during pain would be supported by increased activation of the right aIN, dACC and dorsolateral prefrontal cortex (DLPFC), consistent with compensatory recruitment of the salience network rather than pain processing alone. As secondary objectives, we examined whether pain-related changes in neural activity extended beyond these *a priori* regions, and whether they were associated with individual differences in task performance, pain intensity, or self-reported motivation and fatigue.

## Methods

### Participants

Participants were recruited from the community and a pool of university staff and students in Oxford, UK. Participants were eligible if aged 18-65 years, had no neurological or psychological conditions, no formal diagnoses of conditions affecting attention, no treatment for depression or anxiety in the preceding year, and no contraindications for MRI scanning. Procedures were approved by the Research Ethics Committee of the University of Oxford, and all participants gave written informed consent at the start of the experiment in accordance with the Declaration of Helsinki. Participants were reimbursed with £90 on completion of the study.

No *a priori* power analysis was conducted and sample size was determined by available scanning resources. Sensitivity analyses (pwr package in R; α = 0.05, two-tailed) indicated that the final samples (N = 43 behavioural, N = 42 fMRI) afforded 80% power to detect within-subject effect sizes of Cohen’s d_z_ = 0.44 (i.e. standardised by the SD of difference scores) and correlations of r = 0.42. The study was thus powered for medium-sized effects but less sensitive to smaller ones, particularly in the FDR-corrected brain-behaviour analyses.

### Experimental design

Participants completed a sustained-attention task (the Number Vigilance Test, described below[44]) while undergoing functional magnetic resonance imaging (fMRI). The task was performed under two conditions: a tonic high-force mechanical stimulus (High Force) and a tonic low-force tactile control (Low Force). The experiment employed a within-subjects design with four alternating super-blocks (two High Force, two Low Force), with condition order counterbalanced across participants in a 1:1 ratio. Each super-block was acquired as a separate fMRI run (four runs; two per condition, condition constant within a run). Each run began with a 10-s fixation period, followed by five 60-s task blocks each ending with a 9-s rating period, for a run length of 6 min 0 s and approximately 24 minutes of task fMRI in total. Three 10-minute resting-state runs were also acquired before and after the task; these data are not analysed here and will be reported separately. Order effects on primary outcomes were tested and are reported in Supplementary Table 1.

### Number Vigilance Test

Sustained attention was assessed using an adaptation of the Number Vigilance Test (NVT; Zhao et al., 2024[44]), a continuous-performance paradigm in which briefly presented, masked digits place sustained demands on vigilant attention. On each trial, a single digit (0-9) was presented centrally for 50 ms and masked by a semi-transparent pixelated noise overlay. Participants responded with a right-hand button press to every digit except ’0’ and ’5’ (NoGo targets), for which they withheld the response. Using two NoGo digits rather than a single target controlled for effects of digit identity or shape on responding. The task comprised 1,200 one-second trials organised as four super-blocks × five blocks × 60 trials. The task was implemented in PsychoPy (v2024.2.4). The ratio of Go:NoGo stimuli was 80%:20%. At the end of each 60-trial block, participants rated pain intensity, fatigue, and motivation on 0-10 numerical rating scales (where 0 is no pain, no fatigue, or no motivation) using a right-hand button press.

### Mechanical stimulation

Tonic mechanical stimulation was induced using calibrated PinPrick probes (MRC Systems GmbH, Heidelberg, Germany) applied perpendicular to the skin in the region of the distal phalanx of the left index finger close to the nailbed. Prior to scanning, a thresholding procedure was conducted to calibrate the stimulus intensity for each participant. The Low Force probe was determined as the lowest force that participants could feel (starting at 8 mN). This was selected to control for tactile contact and incidental somatosensory input rather than to eliminate sensation entirely. The High Force probe was determined as the highest force that participants could tolerate for 5 minutes, starting at 512 mN and reducing in steps through the available probe set (256, 128, 64, 32, 16 and 8 mN) if participants rated single stimuli as intolerable or asked to stop during a 5-minute baseline rating period. The two intensities were selected to produce a clear difference in evoked sensation: the High Force probe was intended to evoke a tonic painful and/or unpleasant sensation, whereas the Low Force probe served as a minimally perceptible tactile control. The probe was mounted in a wooden holder to maintain constant location and pressure throughout the task. During each block, either the High Force or Low Force probe was applied continuously. Binary yes/no ratings were collected for whether participants felt the Low Force probe to be painful and/or unpleasant during calibration.

### MRI acquisition

Imaging was performed on a 3T Siemens MAGNETOM Prisma (Siemens Healthineers, Erlangen, Germany) at the Oxford Centre for Integrative Neuroimaging (OxCIN), University of Oxford, using a 32-channel head coil. T1-weighted structural images were acquired with a 3D MPRAGE sequence (TR = 1900 ms; TE = 3.97 ms; TI = 904 ms; flip angle = 8°; 192 sagittal-partition axial slab; FoV = 192 mm; 1 × 1 × 1 mm voxels; acquisition time 5 min 31 s). For each of the four task runs, T2*-weighted BOLD data were acquired with a multiband gradient-echo EPI sequence (TR = 1170 ms; TE = 36 ms; flip angle = 60°; multiband factor = 6; no in-plane acceleration; 84 interleaved axial slices; FoV = 192 mm; 2 × 2 × 2 mm voxels; echo spacing = 0.62 ms; phase-encoding direction A≫P; 308 volumes per run, 6 min 0 s). A dual-echo gradient-echo fieldmap was acquired for distortion correction (TR = 560 ms; TE1 = 4.92 ms; TE2 = 7.38 ms; ΔTE = 2.46 ms; flip angle = 60°; 57 slices; 2 × 2 × 2 mm voxels).

### Behavioural data analysis

Task performance was quantified using signal detection theory. Sensitivity (d′) was calculated as d′ = Φ⁻¹(hit rate) − Φ⁻¹(false-alarm rate), where the hit rate was the proportion of Go trials with a response and the false-alarm rate the proportion of NoGo trials with a response. Both were clipped per participant by condition to (0.00001, 0.99999) to avoid infinite values. Response times were computed for correct Go trials and summarised per participant as the median, given the right-skew of response-time distributions. We additionally derived, per participant and condition, accuracy (computed as balanced accuracy: the mean of the hit rate and the correct-rejection rate, weighting Go and NoGo trials equally given the 4:1 Go:NoGo ratio), response-time variability (coefficient of variation), and post-error slowing (the difference between median response time following a commission error and overall median response time).

Group-level differences between the High Force and Low Force conditions were assessed using paired-samples t-tests on participant means (each participant’s mean across the ten blocks of a given condition); within-subject effect sizes are Cohen’s dz (the mean difference divided by the standard deviation of the difference scores), reported as d. To characterise the time-on-task (vigilance) decrement and test whether it differed by condition, we fitted linear mixed-effects models of performance against block position within condition, with block position × condition as fixed effects and random intercepts and slopes for participants. Trial-level analyses further modelled log-transformed response time (correct Go trials) and commission errors (logistic) as a function of condition × within-block trial position, with random intercepts and slopes for participants.

We examined within-person relationships between block-to-block self-reported pain intensity and task performance using linear mixed-effects models with random intercepts and slopes for participants. Because mean pain differed markedly between conditions, pain ratings were decomposed into within-person fluctuations (block rating minus the participant’s mean for that condition) and a between-person component (participant mean), so that the within-person term was not conflated with the condition contrast. A model using the original overall-mean centring gave the same conclusions and is reported for completeness (Supplementary Table 7).

To test whether pain altered the relationship between response speed and accuracy, we conducted three complementary analyses. At the trial level, we modelled commission errors on NoGo trials as a function of local response speed (the log-transformed median reaction time of the preceding four correct Go trials), condition, and their interaction, using logistic mixed-effects models with random intercepts and speed slopes for participants, adjusting for trial and block position. At the block level, we modelled block accuracy as a function of log median correct-Go reaction time, condition, and their interaction, adjusting for time on task. At the participant level, we correlated force-related changes in median reaction time with force-related changes in accuracy.

As an exploratory analysis, we tested whether baseline psychological characteristics (PHQ-9, GAD-7, STAI-State, STAI-Trait, PSQI, ISI, Chalder Fatigue Scale, PCS, BC-CCI) moderated condition effects on performance, using correlations between questionnaire scores and High Force − Low Force difference scores together with cross-level moderation models.

All analyses were conducted in R (v4.4.2) using the lme4 and lmerTest packages.

### fMRI analysis

#### Preprocessing

Preprocessing was performed using FSL (FMRIB Software Library, v6.0.7). Functional images underwent motion correction using MCFLIRT, correction for susceptibility-induced distortions using fieldmap-based unwarping (FUGUE), spatial smoothing (5 mm FWHM Gaussian kernel), and high-pass temporal filtering (90 s cutoff). Functional images were registered to each participant’s T1-weighted structural image using boundary-based registration (BBR) and subsequently to MNI152 standard space using FNIRT non-linear registration (warp resolution 10 mm).

#### First-level and group-level modelling

First-level analyses were conducted in FEAT with FILM prewhitening. The GLM included four task regressors (Go correct, Go incorrect, NoGo correct, NoGo incorrect), each modelled as a 1-s boxcar at stimulus onset convolved with a double-gamma HRF, with temporal derivatives. The three end-of-block rating screens were modelled as separate nuisance regressors, and the six rigid-body motion parameters together with binary regressors scrubbing volumes with framewise displacement > 0.5 mm were included as confounds. Contrasts comprised each trial type versus baseline, the trial-type comparisons (Go vs. NoGo; Correct vs. Incorrect), and their reverse contrasts.

For each participant, the two runs of each condition were combined at a second level (fixed effects), yielding one High Force and one Low Force contrast image per participant. Group analyses were conducted with FLAME 1 across all 84 second-level contrast images (42 participants × 2 conditions), using a within-subject design that modelled the High Force − Low Force difference as a group-level explanatory variable, one regressor per participant to account for the paired structure, and in the primary model the three subjective-state covariates. Whole-brain maps were cluster-corrected (z > 3.1, p < 0.05), with both directions of each contrast tested.

Two group-level models were estimated. Model 1 included only the condition-difference and subject regressors. Model 2 (primary) additionally included each participant’s High Force − Low Force change scores for pain intensity, fatigue, and motivation as covariates, demeaned across participants, isolating condition effects independent of concurrent changes in subjective state. Model 1 results, consistent with Model 2, are reported in Supplementary Table 8.

#### Interaction contrast

To isolate effects of the High Force condition on successful task performance (rather than pain processing *per se*), we examined the interaction contrast [(Correct > Incorrect) × (High Force > Low Force)]. This contrast identifies brain regions where tonic mechanical pain induced by the High Force probe amplifies the neural differentiation between correct and incorrect trials; that is, regions recruited specifically to support successful performance under pain.

#### Region-of-interest analysis

To examine whether pain-related neural effects were localised to regions implicated in cognitive control and salience processing, we conducted hypothesis-driven region-of-interest (ROI) analyses targeting the dorsal anterior cingulate cortex (dACC), the right dorsal anterior insula (aIN), and the bilateral dorsolateral prefrontal cortex (DLPFC). These regions were selected *a priori* on theoretical grounds: the aIN acts as the primary salience-network hub coordinating switching between executive and default-mode networks, a role that is established as right-lateralised, with the right aIN serving as the network’s outflow hub[30; 37]. The dACC supports performance monitoring and cognitive control during demanding tasks. The DLPFC was included given its established role in the top-down modulation of pain and in maintaining task priorities during pain[2; 19; 32; 40]. For each ROI, we performed voxelwise non-parametric permutation testing within anatomically defined masks using FSL randomise (5,000 permutations, threshold-free cluster enhancement [TFCE], family-wise error-corrected p < 0.05). The dACC mask was defined bilaterally from the Harvard-Oxford cortical atlas, subdivided using the histological boundaries of Vogt et al.[42] consistent with the predominantly bilateral activation profile of the dACC during cognitive control and pain processing. For the insula, we used a right aIN mask defined by Deen et al.[8] rather than the whole insula, given the specific role of the anterior insula in cognitive control and salience processing as described above. The DLPFC mask was the published bilateral DLPFC mask from our previous work[12] (Harvard–Oxford regions corresponding to Brodmann areas 8, 9, 46 and 9/46, thresholded at 50% probability and refined with a grey-matter mask; 4,717 voxels).

#### Brain-behaviour correlations

To examine brain-behaviour relationships, we extracted mean parameter estimates (COPE values) from clusters identified as significant within each ROI (TFCE-corrected *p* < 0.05) for each participant and trial type (Go correct, Go incorrect, NoGo correct, NoGo incorrect, and the Correct > Incorrect contrast). Where no voxels within an ROI survived correction, mean parameter estimates were extracted from the whole anatomical mask for descriptive effect sizes only and were not entered into the brain-behaviour analyses.

High Force minus Low Force parameter estimate differences were then correlated with participants’ force-related changes in reaction time, accuracy, pain intensity, fatigue, and motivation. Correlations were computed separately for each trial type. Results were FDR-corrected (Benjamini-Hochberg [3]) across the eight trial-type contrasts, separately for each behavioural variable within each ROI. This FDR correction applies to the contrast-level effect sizes and correlations computed from cluster parameter estimates, and is separate from, and subsequent to, the voxelwise TFCE family-wise-error correction used to identify significant voxels within each ROI. To remove outliers, participants with parameter estimates exceeding ±3 SD from the group mean on either variable of a given correlation pair were excluded pairwise.

## Results

Forty-five pain-free participants (29 females, 16 males; 44 right-handed, 1 ambidextrous) aged 18-61 years were initially recruited, with mean age 31.07 years (SD = 10.76). The sample was predominantly female, to enable comparison with an ongoing clinical study of chronic pain patients. Two participants did not proceed with the MRI scan due to claustrophobia. All available data were included for each analysis, yielding a final sample of *N* = 43 for behavioural analyses and *N* = 42 for fMRI analyses (one further participant was excluded due to excessive motion). Demographic characteristics and baseline self-report measures are reported in Supplementary Table 2. There were no significant sex differences in demographic characteristics, baseline pain ratings, or questionnaire scores (all *p* > 0.05).

### Self-reported pain, fatigue, and motivation

The mean High Force probe used during MRI scanning was 420.18 mN (SD = 146.58; median = 512; range: 64-512 mN). During calibration, participants confirmed they could perceive the Low Force (8 mN) probe, which was applied at 8 mN for all participants. One participant reported mild pain and discomfort in response to the Low Force stimulus.

The pain manipulation was successful. Self-reported pain intensity was significantly higher during High Force blocks (M = 4.96, SD = 2.14) than Low Force blocks (M = 0.96, SD = 1.20; t(42) = 13.54, p < 0.001, d = 2.07; Figure 1A). Descriptive statistics are across participant-level means; block-level descriptives are given in Supplementary Table 3. Importantly, there were also no significant differences between conditions in self-reported fatigue, t(42) = 1.26, p = 0.213, d = 0.19 (Figure 1B) or motivation, t(42) = 1.28, p = 0.209, d = 0.19 (Figure 1C). These data indicate that the pain manipulation was effective without producing significant group-level differences in fatigue or motivation. Full descriptive statistics for all self-report measures are provided in Supplementary Table 3.

**Figure 1.**
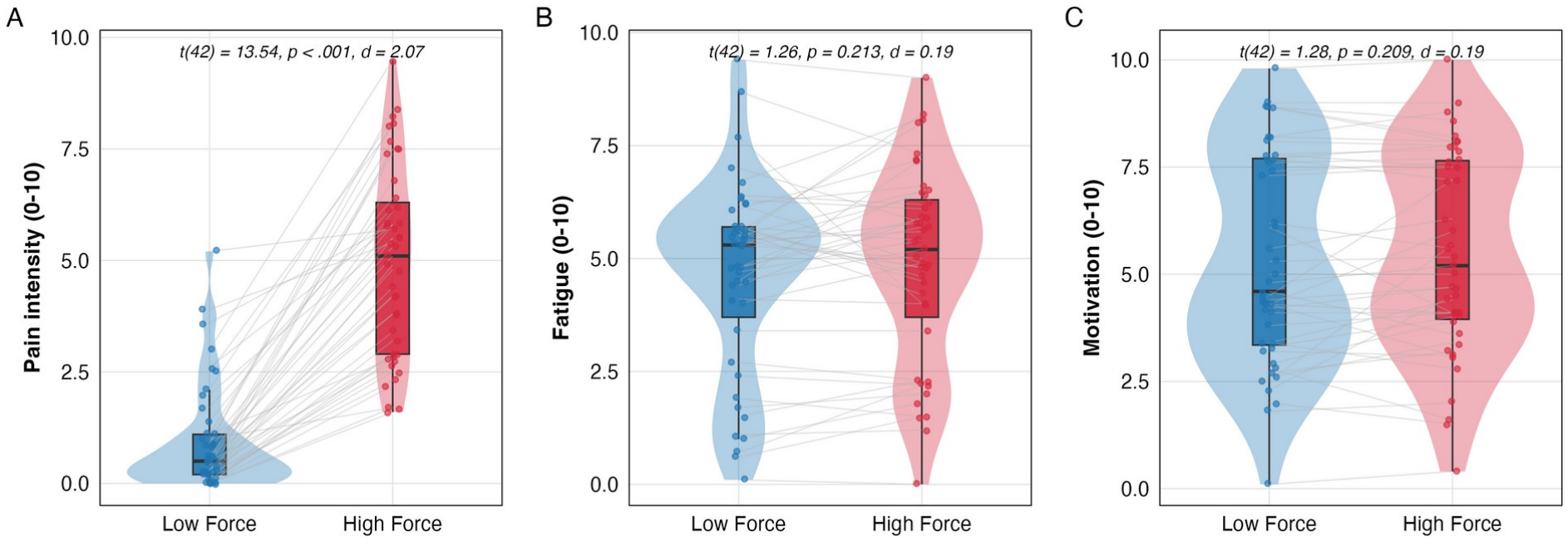
The High Force condition increased pain without altering fatigue or motivation. Self-reported (A) pain intensity, (B) fatigue, and (C) motivation during Low Force and High Force blocks (0–10 scales). Pain intensity was substantially higher during High Force than Low Force blocks (t(42) = 13.54, p < 0.001, d = 2.07), whereas fatigue (t(42) = 1.26, p = 0.213, d = 0.19) and motivation (t(42) = 1.28, p = 0.209, d = 0.19) did not differ between conditions. Violins show the distribution across participants; boxplots show the median and interquartile range; grey lines connect individual participants. N = 43.

### Group-level task performance

At the group level, there was no significant difference in task performance between High Force and Low Force conditions. Sensitivity (d′) did not differ between High Force (M = 0.98, SD = 1.00) and Low Force (M = 0.88, SD = 0.74) blocks, t(42) = 1.19, p = 0.241, d = 0.18 (Figure 2A), nor did balanced accuracy, t(42) = 1.14, p = 0.259, d = 0.17 (Figure 2B). Median RT for correct responses did not differ between conditions, t(42) = 0.79, p = 0.432, d = 0.12 (Figure 2C), nor did RT variability, t(42) = −0.03, p = 0.979, d < 0.01, or post-error slowing, t(42) = 0.47, p = 0.639 (Table 1). Decomposition of d′ into its signal-detection components (hit rate and false-alarm rate) similarly showed no significant differences between conditions (Supplementary Figure 1). These findings suggest that, at the group level, tonic mechanical pain does not impair observed sustained attention performance.

**Figure 2.**
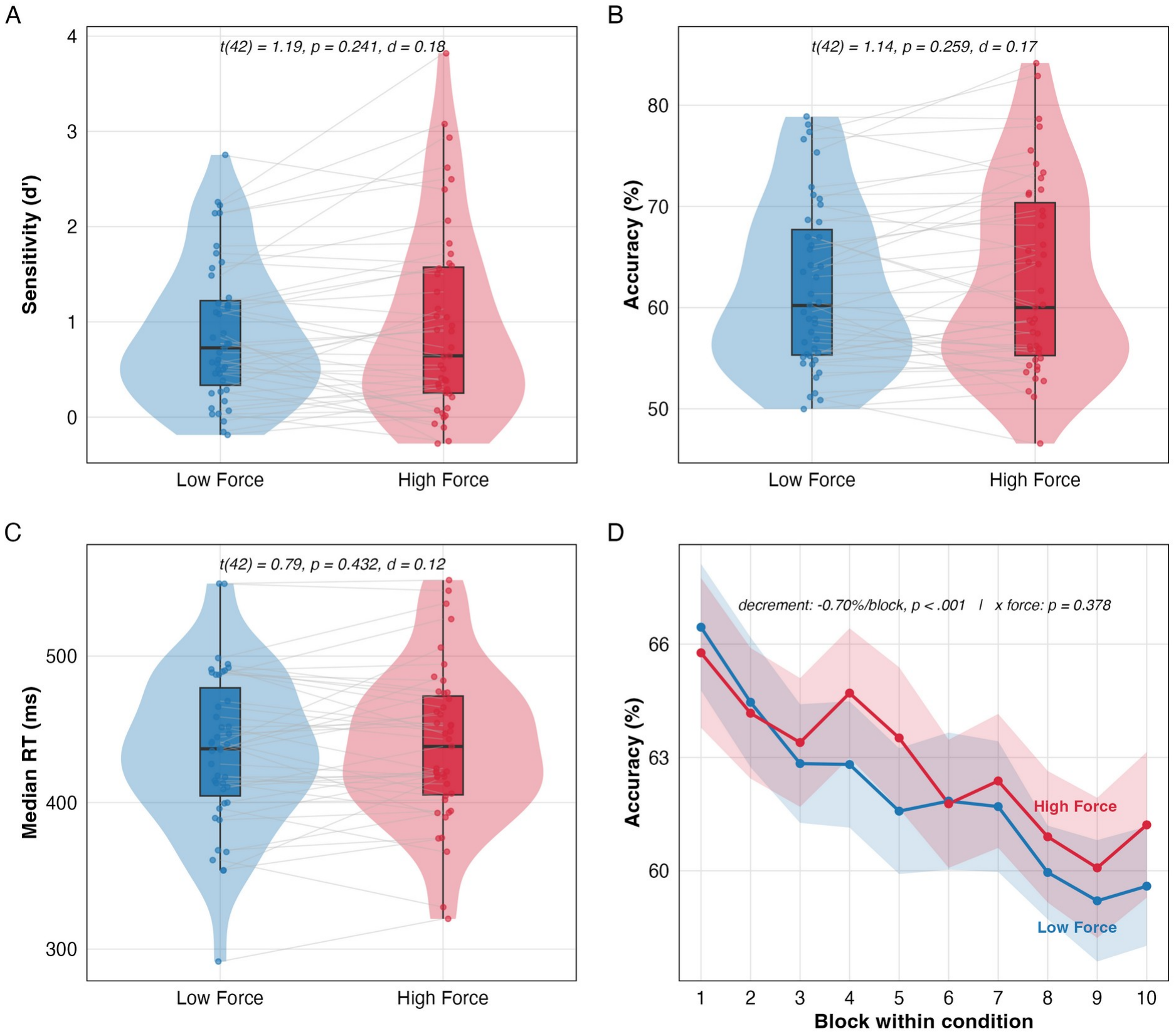
Sustained-attention performance was preserved under tonic pain. (A) Sensitivity (d′), (B) accuracy, and (C) median reaction time did not differ between Low Force and High Force blocks (all p > 0.24). Violins show the distribution across participants; boxplots show the median and interquartile range; points and connecting lines show individual participants. (D) Accuracy declined across successive blocks within a condition (vigilance decrement: −0.70 percentage points per block, p < 0.001), but the rate of decline did not differ between conditions (block × condition, p = 0.378). Points show group means ± 1 SEM at each within-condition block position. N = 43.

**Table 1.** Behavioural performance by force condition. Group-level task-performance measures under Low Force and High Force blocks: sensitivity (d′), accuracy, median reaction time, reaction-time variability (coefficient of variation), post-error slowing, and the vigilance-decrement slope. Values are participant means (averaged across the ten blocks of each condition); statistics are paired-samples t-tests on the High Force − Low Force difference (df = 42). No measure differed significantly between conditions. N = 43.

| **Metric** | **Low Force** | **High Force** | **t(42)** | **p** | **Cohen's d** |
|---|---|---|---|---|---|
| Sensitivity (d') | 0.88 | 0.98 | 1.19 | 0.241 | 0.18 |
| Balanced accuracy (%) | 62 | 62.8 | 1.14 | 0.259 | 0.17 |
| Median RT (ms) | 435.5 | 438.8 | 0.79 | 0.432 | 0.12 |
| RT variability (CV) | 0.321 | 0.321 | -0.03 | 0.979 | 0 |
| Post-error slowing (ms) | 12 | 14.7 | 0.47 | 0.639 | 0.07 |
| Vigilance slope (%/block) | -0.703 | -0.551 | 0.82 | 0.42 | 0.12 |

Neither questionnaire scores nor demographic variables were significantly associated with overall performance metrics or with pain-related changes in accuracy, reaction time, or sensitivity after FDR correction. Cross-level moderation analyses testing whether baseline characteristics moderated the within-person pain × condition effect on accuracy were similarly non-significant (Supplementary Tables 4 and 5).

### Time-on-task effects

Performance showed a reliable vigilance decrement over time on task. Accuracy declined across block position within condition (β = –0.70 percentage points per block, p < 0.001; Figure 2D), accompanied by faster correct-trial response times and higher false-alarm rates (Supplementary Figure 2C-D). However, this decrement did not differ between conditions (block × condition, p = 0.378 for accuracy), indicating that tonic pain did not accelerate the time-on-task decline (Supplementary Figure 2). Within-super-block error-rate drift also did not differ between conditions (p = 0.534; Supplementary Figure 3). Trial-level models also showed no effect of condition, and no condition × within-block position interaction, on either response time or commission errors (Supplementary Table 6).

### Within-person relationship between pain intensity and performance

We tested whether block-to-block fluctuations in self-reported pain intensity were associated with task performance, and whether any such relationship differed by condition. With pain centred within participant and condition, within-person pain fluctuations were not associated with accuracy (likelihood-ratio χ²(1) = 0.27, p = 0.601) and did not interact with condition (χ²(1) = 1.35, p = 0.245; Supplementary Figure 4). Results for reaction time were likewise non-significant (within-person slope χ²(1) = 3.73, p = 0.054; interaction χ²(1) = 0.06, p = 0.811), as was the within-person pain–accuracy slope within High Force blocks alone (χ²(1) = 0.97, p = 0.324). Centring pain on each participant’s overall mean gave the same conclusions (accuracy interaction χ²(1) = 0.75, p = 0.385; reaction time χ²(1) = 0.21, p = 0.644). Within-person fluctuations in fatigue were likewise unrelated to performance or speed. Full model parameters are reported in Supplementary Tables 7 and 9.

Thus, we did not observe that tonic mechanical pain altered sustained-attention performance either at group level or within individuals. Counterbalancing analyses found that starting condition (High Force-first vs. Low Force-first) did not significantly affect sensitivity, accuracy, or pain ratings, though Order × Condition interactions were observed for RT (p = 0.004) and fatigue (p < 0.001).

### Speed-accuracy relationship

Response speed predicted accuracy in the expected direction at both the trial and block level: NoGo commission errors were more likely when the preceding Go responses were faster (β = −1.36 per log-unit, z = −7.89, p < 0.001), and blocks with slower response times were more accurate (β = 14.8 percentage points per log-unit, p < 0.001). However, the trial-level speed–accuracy relationship did not differ between conditions (interaction χ²(1) = 2.21, p = 0.137), and force-related changes in median reaction time were unrelated to force-related changes in accuracy across participants (r = 0.18 [−0.13, 0.45], p = 0.255; Supplementary Figure 9). The block-level relationship between slower responding and higher accuracy was somewhat steeper under High Force (interaction χ²(1) = 5.54, p = 0.019; simple slopes 14.8 (Low Force) vs 23.0 (High Force) percentage points per log-unit), indicating that block-to-block variation in engagement was more consequential for accuracy during pain, although mean speed and accuracy were unchanged. Together, these analyses indicate that preserved accuracy under pain was not achieved by trading speed for accuracy (Supplementary Table 9).

Whole-brain fMRI results: High Force > Low Force by trial type

Whole-brain analysis (Model 2; FLAME 1, cluster-corrected *z* > 3.1, *p* < 0.05) identified significant High Force > Low Force clusters for correct Go, correct NoGo, and incorrect NoGo trials, and for the Correct > Incorrect interaction contrast (Table 2, Figure 3). No significant clusters were observed for incorrect Go trials, or for the reverse contrast (Low Force > High Force) in any trial type.

**Figure 3.**
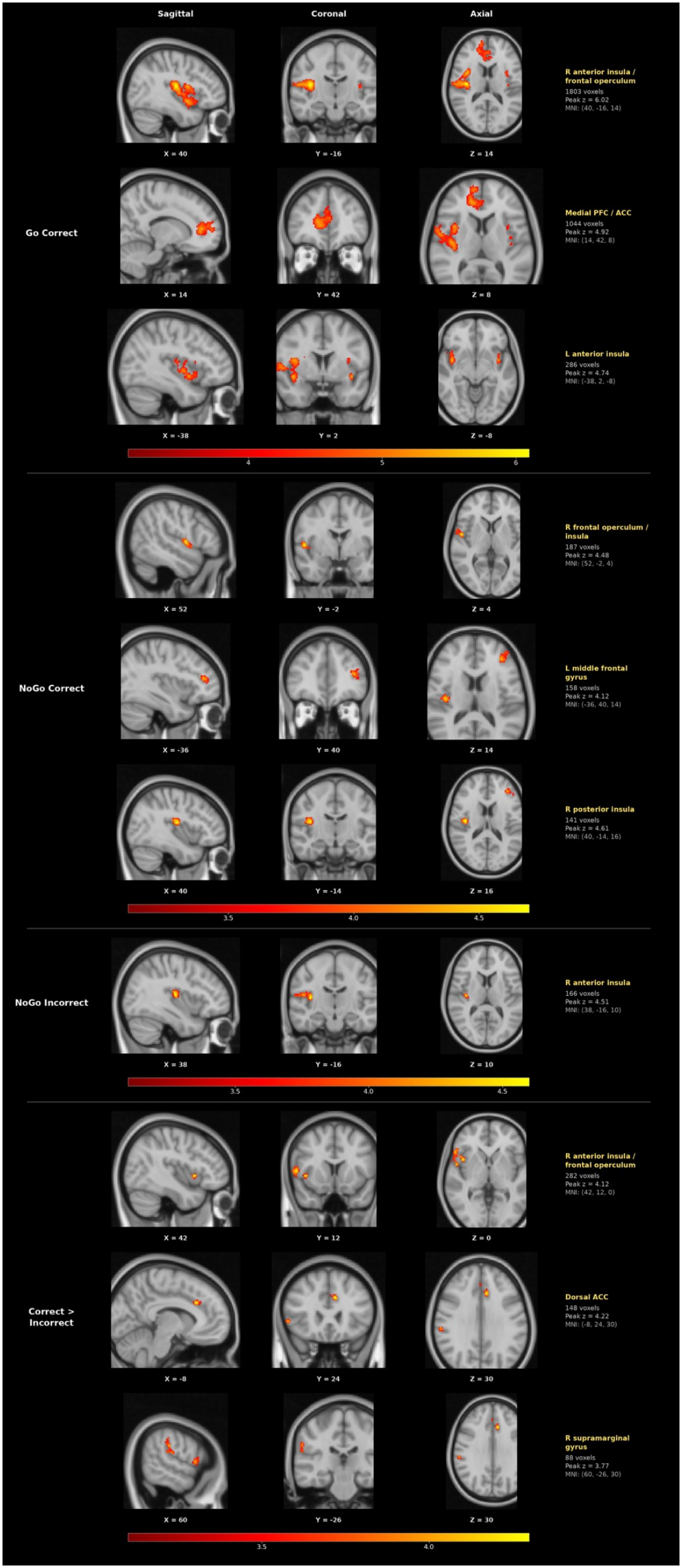
Whole-brain High Force > Low Force activation by trial type (Model 2). Regions showing significantly greater activation during High Force than Low Force blocks for each trial type and for the Correct > Incorrect interaction contrast (FLAME 1, cluster-corrected z > 3.1, p < 0.05; controlling for change in pain, fatigue, and motivation; N = 42). For each cluster, orthogonal sagittal, coronal, and axial slices are centred on the peak voxel (MNI coordinates and peak z indicated at right). The Correct > Incorrect interaction comprised three clusters: right anterior insula/frontal operculum (282 voxels), dorsal anterior cingulate cortex (148 voxels), and right supramarginal gyrus (88 voxels). No clusters survived for incorrect Go trials, nor for the reverse (Low Force > High Force) contrast in any trial type. Colour scale denotes z-statistic; images in radiological convention.

**Table 2.** Whole-brain clusters surviving cluster-based correction for the High Force > Low Force contrast by trial type (Model 2). Clusters exceeding the corrected threshold (FLAME 1, z > 3.1, cluster p < 0.05) for each trial type and for the Correct > Incorrect interaction contrast, controlling for change in pain, fatigue, and motivation (N = 42). For each cluster, voxel extent, peak z-statistic, and MNI coordinates of the peak and centre of gravity (COG) are reported, with anatomical labels from the Harvard–Oxford Cortical Structural Atlas. All clusters are High Force > Low Force; no clusters survived correction for incorrect Go trials, nor for the reverse (Low Force > High Force) contrast in any trial type. Coordinates in MNI152 standard space.

| **Trial type** | **Voxels** | **Cluster p** | **Peak region** | **Peak z** | **Peak x, y, z** | **COG region** | **COG x, y, z** |
|---|---|---|---|---|---|---|---|
| Correct > Incorrect | 282 | 3.01E-05 | Insular Cortex (36%) | 4.12 | 42, 12, 0 | Frontal Operculum Cortex (6%) | 53, 13, 3 |
| Correct > Incorrect | 148 | 0.00368 | Paracingulate Gyrus (37%) | 4.22 | -8, 24, 30 | Paracingulate Gyrus (77%) | -3, 31, 35 |
| Correct > Incorrect | 88 | 0.0495 | Parietal Operculum Cortex (11%) | 3.77 | 60, -26, 30 | Parietal Operculum Cortex (22%) | 60, -27, 25 |
| Go correct | 1803 | 3.16E-17 | Insular Cortex (35%) | 6.02 | 40, -16, 14 | Central Opercular Cortex (52%) | 45, -6, 8 |
| Go correct | 1044 | 8.98E-12 | Paracingulate Gyrus (16%) | 4.92 | 14, 42, 8 | Paracingulate Gyrus (44%) | 9, 45, 12 |
| Go correct | 286 | 0.000134 | Insular Cortex (69%) | 4.74 | -38, 2, -8 | Insular Cortex (59%) | -38, -1, 2 |
| NoGo correct | 187 | 0.00141 | Central Opercular Cortex (62%) | 4.48 | 52, -2, 4 | Central Opercular Cortex (65%) | 56, 2, 4 |
| NoGo correct | 158 | 0.00401 | L Middle Frontal Gyrus (38%) | 4.12 | -36, 40, 14 | L Middle Frontal Gyrus (61%) | -39, 42, 13 |
| NoGo correct | 141 | 0.0076 | Central Opercular Cortex (43%) | 4.61 | 40, -14, 16 | Central Opercular Cortex (72%) | 41, -15, 17 |
| NoGo incorrect | 166 | 0.00941 | Insular Cortex (54%) | 4.51 | 38, -16, 10 | Central Opercular Cortex (59%) | 44, -16, 14 |

The Correct > Incorrect (High Force > Low Force) interaction yielded three clusters, in the right aIN/frontal operculum (282 voxels), dACC (148 voxels), and right supramarginal gyrus (88 voxels) (Table 2, Figure 3). The same aIN and dACC clusters were present in the base model (Model 1; Supplementary Table 8).

### Region-of-interest analysis

Pain-related activation was preferentially associated with correct performance across the right aIN and dACC, but not the DLPFC (FSL randomise, TFCE, FWE-corrected p < 0.05; Figure 4). We identified significant Correct > Incorrect (High Force > Low Force) effects within the right aIN and dACC (Table 3; right aIN: d = 0.68, p_FDR < 0.001; dACC: d = 0.61, p_FDR = 0.003), but not the DLPFC. In the right aIN, both Go correct (d = 0.52, p_FDR = 0.005) and NoGo correct (d = 0.47, p_FDR = 0.008) showed significant High Force > Low Force increases, whereas Go incorrect did not (d = −0.14, p = 0.374). The dACC showed a similar pattern, with the strongest effect for the Correct > Incorrect contrast; individual Go-correct and NoGo-correct effects were positive but did not survive FDR correction (Table 3). Across the aIN and dACC, pain-related recruitment was specific to correct performance, consistent with compensatory engagement of the salience network in support of successful task performance (Figure 4).

**Figure 4.**
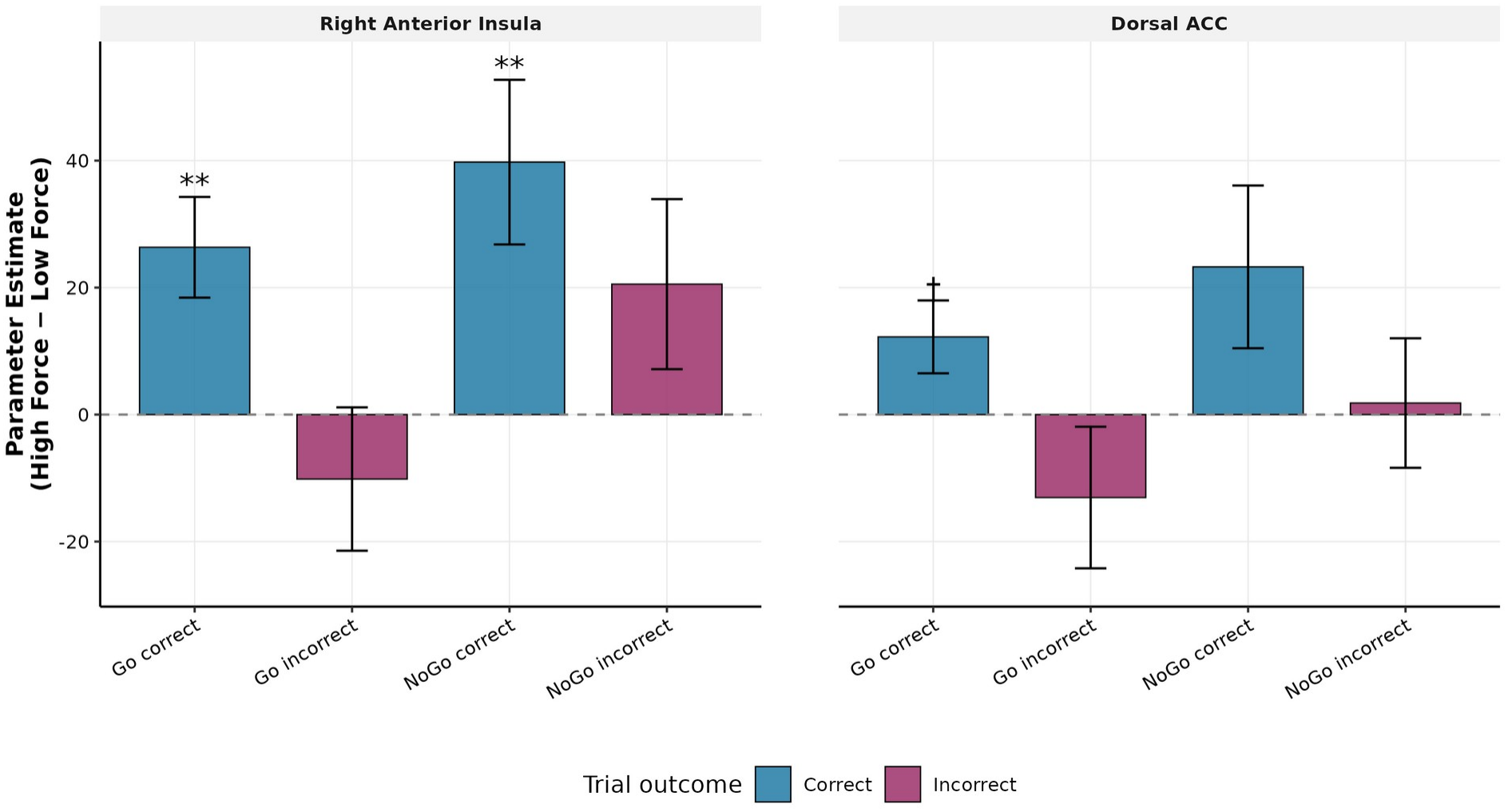
Pain-related recruitment of the anterior insula and dorsal ACC was specific to correct performance. Mean High Force − Low Force parameter-estimate differences (± 1 SEM) for each trial type, extracted from significant clusters within the right anterior insula and dorsal ACC (Model 2; adjusted for change in pain, fatigue, and motivation). Both regions showed the largest pain-related increases for correct trials (Go correct, NoGo correct), with no increase for Go incorrect trials. Bar colour denotes trial outcome (blue, correct; magenta, incorrect). Symbols denote FDR-corrected significance of one-sample t-tests on the High Force − Low Force difference (†p_FDR < 0.10, *p_FDR < 0.05, **p_FDR < 0.01, ***p_FDR < 0.001; full statistics in Table 3). N = 41–42 (outlier exclusion at |z| > 3).

**Table 3.** High Force − Low Force parameter-estimate differences by trial type and region of interest (Model 2). Mean (SD) High Force − Low Force differences in parameter estimates (COPE values), extracted from significant clusters identified by FSL randomise (TFCE, FWE-corrected p < 0.05) within the anatomically defined right anterior insula and dorsal ACC masks, adjusted for change in pain, fatigue, and motivation. Statistics are one-sample t-tests on the High Force − Low Force difference score; p_FDR denotes Benjamini–Hochberg false-discovery-rate correction across the eight trial-type contrasts within each ROI (applied to contrast-level statistics, separately from the voxelwise TFCE correction). Sample size varies (N = 41–42) owing to exclusion of outliers (|z| > 3). †p < 0.10, *p < 0.05, **p < 0.01, ***p < 0.001.

| **Contrast** | **n** | **Diff M (SD)** | **t (df)** | **p** | **sig** | **p_FDR** | **sig FDR** | **Cohen's d** |
|---|---|---|---|---|---|---|---|---|
| ***Right Anterior Insula*** |  |  |  |  |  |  |  |  |
| Correct > Incorrect | 41 | 33.612 (49.109) | 4.38 (40) | <0.001 | *** | <0.001 | *** | 0.68 |
| Go correct | 41 | 26.347 (50.785) | 3.32 (40) | 0.002 | ** | 0.005 | ** | 0.52 |
| Go correct > Go incorrect | 42 | 37.327 (62.696) | 3.86 (41) | <0.001 | *** | 0.002 | ** | 0.6 |
| Go incorrect | 41 | -10.155 (72.304) | -0.90 (40) | 0.374 |  | 0.374 |  | -0.14 |
| Go > NoGo | 42 | -16.311 (56.316) | -1.88 (41) | 0.068 | † | 0.09 | † | -0.29 |
| NoGo correct | 42 | 39.763 (84.034) | 3.07 (41) | 0.004 | ** | 0.008 | ** | 0.47 |
| NoGo correct > NoGo incorrect | 41 | 31.004 (84.613) | 2.35 (40) | 0.024 | * | 0.038 | * | 0.37 |
| NoGo incorrect | 42 | 20.541 (86.802) | 1.53 (41) | 0.133 |  | 0.152 |  | 0.24 |
| ***Dorsal ACC*** |  |  |  |  |  |  |  |  |
| Correct > Incorrect | 41 | 29.807 (49.050) | 3.89 (40) | <0.001 | *** | 0.003 | ** | 0.61 |
| Go correct | 41 | 12.237 (36.747) | 2.13 (40) | 0.039 | * | 0.078 | † | 0.33 |
| Go correct > Go incorrect | 42 | 27.662 (54.221) | 3.31 (41) | 0.002 | ** | 0.008 | ** | 0.51 |
| Go incorrect | 41 | -13.064 (71.403) | -1.17 (40) | 0.248 |  | 0.284 |  | -0.18 |
| Go > NoGo | 41 | -9.454 (31.555) | -1.92 (40) | 0.062 | † | 0.0996 | † | -0.3 |
| NoGo correct | 41 | 23.264 (82.052) | 1.82 (40) | 0.077 | † | 0.103 |  | 0.28 |
| NoGo correct > NoGo incorrect | 41 | 31.589 (88.548) | 2.28 (40) | 0.028 | * | 0.074 | † | 0.36 |
| NoGo incorrect | 41 | 1.815 (65.314) | 0.18 (40) | 0.86 |  | 0.86 |  | 0.03 |

In the bilateral DLPFC, no voxels survived TFCE correction for the Correct > Incorrect (High Force > Low Force) contrast (minimum FWE-corrected p = 0.058, at a single right middle-frontal-gyrus voxel, MNI 38, 26, 44; reverse contrast, all corrected p > 0.99). Mask-average effect sizes showed a pattern directionally similar to, but weaker than, that in the aIN and dACC, with no contrast surviving FDR correction (largest: NoGo correct, d = 0.42, p_FDR = 0.080; Correct > Incorrect, d = 0.31, p_FDR = 0.177; Supplementary Table 10).

Brain-behaviour correlations

To interrogate whether these pain-related clusters related to behaviour, we correlated their parameter estimates with pain-related changes in performance and subjective state. The most robust associations involved the dACC and subjective state (Table 4). Greater High Force > Low Force dACC activation during correct Go trials was associated with smaller pain-related reductions in motivation (r = 0.50, p_FDR = 0.008; Figure 5C) and smaller increases in fatigue (r = −0.37, p_FDR = 0.044; Figure 5B). A comparable fatigue association was observed in the right aIN, although it did not survive correction for multiple comparisons (r = −0.41, p = 0.007, p_FDR = 0.059; Figure 5B). Comparable associations were present for Go-incorrect trials (motivation: r = 0.44, p_FDR = 0.015; fatigue: r = −0.47, p_FDR = 0.014; Supplementary Figures 6-7), indicating that dACC-state associations were not specific to correct trials, consistent with a general link between recruitment and preserved subjective state rather than a correct-trial-specific mechanism. By contrast, ROI activation was unrelated to the force-related change in pain intensity in either region (both r ≈ 0.02, p > 0.90; Figure 5A), and was not associated with force-related changes in reaction time or accuracy for any trial type after FDR correction (all p_FDR ≥ 0.127; Table 4; Supplementary Figures 5 and 8). Thus, dACC recruitment was associated with preserved motivation and smaller increases in fatigue, rather than with perceived pain severity, and was not explained by a speed–accuracy trade-off (Supplementary Figures 8-9).

**Figure 5.**
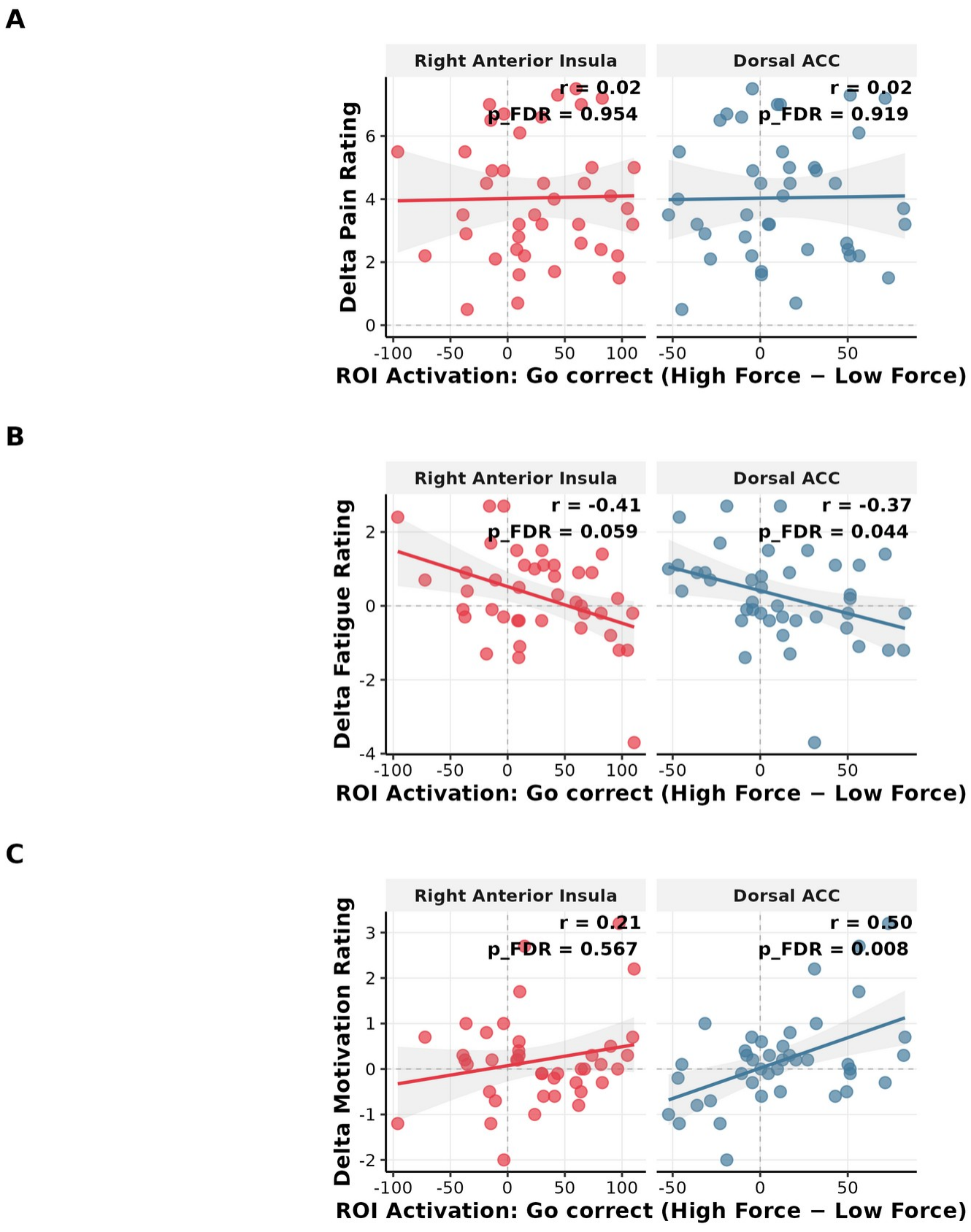
Neural recruitment tracked buffered motivation and fatigue, not perceived pain. Associations between High Force − Low Force ROI activation during correct Go trials and pain-related change in (A) pain intensity, (B) fatigue, and (C) motivation, for the right anterior insula (left) and dorsal ACC (right). ROI activation was unrelated to the change in pain intensity in either region (both p > 0.90; A), indicating that recruitment did not simply track perceived pain. In contrast, greater dorsal ACC recruitment was associated with smaller pain-related reductions in motivation (r = 0.50, p_FDR = 0.008; C) and smaller pain-related increases in fatigue (r = −0.37, p_FDR = 0.044; B). A comparable fatigue association in the right anterior insula did not survive correction for multiple comparisons (r = −0.41, p_FDR = 0.059; B). FDR correction (Benjamini–Hochberg) was applied across the eight trial-type contrasts within each region and behavioural measure. Points show individual participants; lines show the OLS fit with 95% CI. Outliers (|z| > 3) excluded. N = 41.

**Table 4.** Brain–behaviour correlations between ROI activation and pain-related change in behaviour and subjective state. Pearson correlations between High Force − Low Force parameter-estimate differences (each trial type, per ROI) and pain-related changes in reaction time, accuracy, pain intensity, fatigue, and motivation. Correlations were computed separately for each trial type and FDR-corrected (Benjamini–Hochberg) across the eight trial-type contrasts within each ROI and behavioural measure. Pearson r [95% CI] and both uncorrected and FDR-corrected p-values are reported. Outliers excluded (|z| > 3); N = 41–42. †p < 0.10, *p < 0.05, **p < 0.01, ***p < 0.001.

| **Contrast** | **Behaviour** | **n** | **r [95% CI]** | **p** | **sig** | **p_FDR** | **sig FDR** |
|---|---|---|---|---|---|---|---|
| ***Right Anterior Insula*** |  |  |  |  |  |  |  |
| Correct > Incorrect | Delta Accuracy | 41 | 0.19 [-0.12, 0.47] | 0.234 |  | 0.468 |  |
|  | Delta Fatigue | 41 | 0.18 [-0.14, 0.46] | 0.262 |  | 0.349 |  |
|  | Delta Motivation | 41 | -0.20 [-0.47, 0.12] | 0.221 |  | 0.567 |  |
|  | Delta Pain | 41 | 0.06 [-0.25, 0.36] | 0.705 |  | 0.954 |  |
|  | Delta RT | 41 | 0.08 [-0.23, 0.38] | 0.606 |  | 0.693 |  |
| Go correct | Delta Accuracy | 41 | -0.04 [-0.35, 0.27] | 0.787 |  | 0.9 |  |
|  | Delta Fatigue | 41 | -0.41 [-0.64, -0.12] | 0.007 | ** | 0.059 | † |
|  | Delta Motivation | 41 | 0.21 [-0.10, 0.49] | 0.181 |  | 0.567 |  |
|  | Delta Pain | 41 | 0.02 [-0.29, 0.33] | 0.901 |  | 0.954 |  |
|  | Delta RT | 41 | 0.12 [-0.20, 0.41] | 0.47 |  | 0.626 |  |
| Go correct > Go incorrect | Delta Accuracy | 42 | -0.01 [-0.31, 0.29] | 0.939 |  | 0.939 |  |
|  | Delta Fatigue | 42 | 0.08 [-0.22, 0.38] | 0.593 |  | 0.593 |  |
|  | Delta Motivation | 42 | -0.09 [-0.39, 0.22] | 0.556 |  | 0.636 |  |
|  | Delta Pain | 42 | 0.09 [-0.22, 0.38] | 0.588 |  | 0.954 |  |
|  | Delta RT | 42 | -0.16 [-0.44, 0.15] | 0.32 |  | 0.513 |  |
| Go incorrect | Delta Accuracy | 41 | 0.05 [-0.26, 0.35] | 0.745 |  | 0.9 |  |
|  | Delta Fatigue | 41 | -0.27 [-0.53, 0.04] | 0.086 | † | 0.229 |  |
|  | Delta Motivation | 41 | 0.17 [-0.14, 0.46] | 0.284 |  | 0.567 |  |
|  | Delta Pain | 41 | 0.02 [-0.28, 0.33] | 0.877 |  | 0.954 |  |
|  | Delta RT | 41 | 0.19 [-0.12, 0.47] | 0.226 |  | 0.453 |  |
| Go > NoGo | Delta Accuracy | 42 | -0.21 [-0.48, 0.10] | 0.188 |  | 0.468 |  |
|  | Delta Fatigue | 42 | -0.20 [-0.47, 0.11] | 0.214 |  | 0.342 |  |
|  | Delta Motivation | 42 | 0.04 [-0.27, 0.34] | 0.82 |  | 0.82 |  |
|  | Delta Pain | 42 | 0.15 [-0.16, 0.44] | 0.335 |  | 0.954 |  |
|  | Delta RT | 42 | 0.01 [-0.29, 0.31] | 0.939 |  | 0.939 |  |
| NoGo correct | Delta Accuracy | 42 | 0.22 [-0.09, 0.49] | 0.159 |  | 0.468 |  |
|  | Delta Fatigue | 42 | -0.22 [-0.49, 0.09] | 0.17 |  | 0.341 |  |
|  | Delta Motivation | 42 | 0.12 [-0.19, 0.41] | 0.433 |  | 0.58 |  |
|  | Delta Pain | 42 | -0.01 [-0.31, 0.30] | 0.954 |  | 0.954 |  |
|  | Delta RT | 42 | 0.37 [0.07, 0.61] | 0.016 | * | 0.127 |  |
| NoGo correct > NoGo incorrect | Delta Accuracy | 41 | 0.21 [-0.11, 0.48] | 0.197 |  | 0.468 |  |
|  | Delta Fatigue | 41 | 0.11 [-0.21, 0.40] | 0.51 |  | 0.583 |  |
|  | Delta Motivation | 41 | -0.13 [-0.42, 0.19] | 0.435 |  | 0.58 |  |
|  | Delta Pain | 41 | 0.04 [-0.28, 0.34] | 0.826 |  | 0.954 |  |
|  | Delta RT | 41 | 0.23 [-0.08, 0.50] | 0.146 |  | 0.414 |  |
| NoGo incorrect | Delta Accuracy | 42 | -0.17 [-0.45, 0.15] | 0.296 |  | 0.473 |  |
|  | Delta Fatigue | 42 | -0.35 [-0.59, -0.05] | 0.024 | * | 0.096 | † |
|  | Delta Motivation | 42 | 0.20 [-0.11, 0.47] | 0.207 |  | 0.567 |  |
|  | Delta Pain | 42 | -0.05 [-0.35, 0.26] | 0.754 |  | 0.954 |  |
|  | Delta RT | 42 | 0.22 [-0.09, 0.49] | 0.155 |  | 0.414 |  |
| ***Dorsal ACC*** |  |  |  |  |  |  |  |
| Correct > Incorrect | Delta Accuracy | 41 | -0.07 [-0.37, 0.24] | 0.646 |  | 0.765 |  |
|  | Delta Fatigue | 41 | 0.14 [-0.17, 0.43] | 0.38 |  | 0.507 |  |
|  | Delta Motivation | 41 | -0.23 [-0.50, 0.08] | 0.147 |  | 0.222 |  |
|  | Delta Pain | 41 | 0.21 [-0.10, 0.49] | 0.178 |  | 0.713 |  |
|  | Delta RT | 41 | -0.06 [-0.36, 0.25] | 0.704 |  | 0.805 |  |
| Go correct | Delta Accuracy | 41 | -0.14 [-0.43, 0.18] | 0.397 |  | 0.765 |  |
|  | Delta Fatigue | 41 | -0.37 [-0.61, -0.07] | 0.016 | * | 0.044 | * |
|  | Delta Motivation | 41 | 0.50 [0.22, 0.70] | <.001 | *** | 0.008 | ** |
|  | Delta Pain | 41 | 0.02 [-0.29, 0.32] | 0.919 |  | 0.919 |  |
|  | Delta RT | 41 | 0.26 [-0.05, 0.52] | 0.103 |  | 0.226 |  |
| Go correct > Go incorrect | Delta Accuracy | 42 | -0.05 [-0.35, 0.26] | 0.765 |  | 0.765 |  |
|  | Delta Fatigue | 42 | 0.39 [0.10, 0.62] | 0.011 | * | 0.044 | * |
|  | Delta Motivation | 42 | -0.29 [-0.55, 0.01] | 0.059 | † | 0.118 |  |
|  | Delta Pain | 42 | 0.24 [-0.07, 0.51] | 0.124 |  | 0.713 |  |
|  | Delta RT | 42 | -0.27 [-0.53, 0.04] | 0.082 | † | 0.226 |  |
| Go incorrect | Delta Accuracy | 41 | -0.05 [-0.35, 0.26] | 0.749 |  | 0.765 |  |
|  | Delta Fatigue | 41 | -0.47 [-0.68, -0.19] | 0.002 | ** | 0.014 | * |
|  | Delta Motivation | 41 | 0.44 [0.16, 0.66] | 0.004 | ** | 0.015 | * |
|  | Delta Pain | 41 | -0.14 [-0.43, 0.18] | 0.384 |  | 0.884 |  |
|  | Delta RT | 41 | 0.36 [0.05, 0.60] | 0.022 | * | 0.179 |  |
| Go > NoGo | Delta Accuracy | 41 | -0.08 [-0.37, 0.24] | 0.64 |  | 0.765 |  |
|  | Delta Fatigue | 41 | -0.11 [-0.41, 0.20] | 0.486 |  | 0.556 |  |
|  | Delta Motivation | 41 | 0.02 [-0.29, 0.32] | 0.922 |  | 0.922 |  |
|  | Delta Pain | 41 | 0.07 [-0.24, 0.37] | 0.663 |  | 0.884 |  |
|  | Delta RT | 41 | 0.01 [-0.30, 0.32] | 0.94 |  | 0.94 |  |
| NoGo correct | Delta Accuracy | 41 | -0.06 [-0.36, 0.26] | 0.726 |  | 0.765 |  |
|  | Delta Fatigue | 41 | -0.26 [-0.52, 0.05] | 0.103 |  | 0.165 |  |
|  | Delta Motivation | 41 | 0.22 [-0.09, 0.49] | 0.166 |  | 0.222 |  |
|  | Delta Pain | 41 | 0.04 [-0.27, 0.35] | 0.781 |  | 0.893 |  |
|  | Delta RT | 41 | 0.23 [-0.08, 0.51] | 0.141 |  | 0.226 |  |
| NoGo correct > NoGo incorrect | Delta Accuracy | 41 | -0.11 [-0.40, 0.21] | 0.507 |  | 0.765 |  |
|  | Delta Fatigue | 41 | -0.09 [-0.39, 0.22] | 0.57 |  | 0.57 |  |
|  | Delta Motivation | 41 | -0.05 [-0.35, 0.26] | 0.743 |  | 0.849 |  |
|  | Delta Pain | 41 | 0.09 [-0.22, 0.39] | 0.576 |  | 0.884 |  |
|  | Delta RT | 41 | 0.10 [-0.21, 0.40] | 0.536 |  | 0.714 |  |
| NoGo incorrect | Delta Accuracy | 41 | -0.15 [-0.44, 0.17] | 0.351 |  | 0.765 |  |
|  | Delta Fatigue | 41 | -0.27 [-0.53, 0.04] | 0.091 | † | 0.165 |  |
|  | Delta Motivation | 41 | 0.36 [0.06, 0.60] | 0.021 | * | 0.057 | † |
|  | Delta Pain | 41 | -0.08 [-0.38, 0.23] | 0.617 |  | 0.884 |  |
|  | Delta RT | 41 | 0.25 [-0.06, 0.52] | 0.117 |  | 0.226 |  |

## Discussion

In this study we examined the neural mechanisms of sustained attention during tonic mechanical pain. We report three principal findings. First, sustained attention was behaviourally preserved across both conditions: sensitivity, accuracy, reaction time, and reaction-time variability did not differ between High Force and Low Force conditions, and within-person fluctuations in pain intensity were unrelated to performance. Second, tonic pain amplified the neural differentiation between correct and incorrect trials in two hypothesis-driven regions of interest (right aIN and dACC), with increased activation for correct Go and NoGo trials but not for errors, consistent with compensatory recruitment in support of successful performance. Third, dACC recruitment during Go trials, correct and incorrect alike, was associated with preserved motivation and smaller increases in fatigue, but not with task performance or pain intensity, suggesting a motivational-maintenance function.

### Preserved performance under tonic pain

The absence of a group-level performance deficit is consistent with prior work. Moore et al. found that thermal pain impaired working memory (n-back), attentional switching, and divided attention, while continuous (sustained attention) performance was unaffected[23]. Similarly, Seminowicz and Davis demonstrated that cognitive-related brain activity remains remarkably robust during concurrent electrical pain[31]. The present findings extend these observations to tonic mechanical pain, a stimulus modality and duration closer to clinical musculoskeletal pain[15]. Preservation of performance despite a robust manipulation suggests the demands of the Number Vigilance Test (NVT) were within the range maintainable through compensation, consistent with the load-dependent framework in which moderate pain is offset by control recruitment whereas severe pain exceeds compensatory capacity[31], paralleling compensation-related over-recruitment in cognitive ageing[28]. It also accords with the neurocognitive model of attention to pain, in which bottom-up capture by pain is precluded when top-down engagement is sufficiently strong[17].

Our within-person analyses reinforced this: block-to-block fluctuations in pain intensity were not related to accuracy or speed in either the High or Low Force condition. Nor was preservation achieved by strategic slowing: response speed did not differ between conditions, the trial-level relationship between speed and commission errors was unchanged under pain, and individual pain-related changes in speed were unrelated to changes in accuracy. The one qualification is that the block-level coupling between slower responding and higher accuracy was steeper under High Force, suggesting that performance during pain may be more dependent on fluctuations in task engagement, converging with the motivational interpretation of the dACC findings below.

Thus, if performance is preserved while pain is unambiguously perceived, the mechanism of preservation may be sought at the neural level. Baseline psychological characteristics did not moderate the effect of pain on performance, despite prior work implicating catastrophising in amplified attentional interference[7; 41]. However, this may reflect the low symptom burden of our healthy sample.

### Compensatory recruitment in the salience network

Our central neuroimaging finding is that pain amplified the neural differentiation between correct and incorrect trials in the right aIN and dACC. This interaction cannot be explained by pain processing alone, which would increase the BOLD signal regardless of accuracy. Activity in the aIN and dACC may be understood to reflect detection of salient, behaviourally relevant events rather than nociception specifically[16], and the interaction contrast investigates this property. Although large-scale reverse inference has suggested the dACC is selective for pain[18], that account predicts activation tracking pain presence and intensity irrespective of performance. We instead observed amplification specifically on correct trials and no association with pain intensity, favouring a salience/control interpretation here. The interaction approach also distinguishes our findings from earlier work examining main effects of pain on cognitive activity[31; 33].

The right aIN showed the most consistent pattern, with significant increases for correct Go and NoGo trials but not errors. This profile fits the aIN’s role as a hub detecting salient events, activating the central executive network and deactivating the default mode network[21; 22; 30; 37; 39]. This profile also fits the cingulo-opercular system’s stable maintenance of task set across task epochs[9], a control mode whose timescale matches the tonic character of both task and pain, and moment-to-moment arbitration between pain and task processing in the dynamic pain connectome[14]. Medina and Hughes demonstrated that tonic cold pain involves excitatory periaqueductal grey-to-aIN effective connectivity[20]. Our findings complement this by showing that, when a task is present, aIN activity increases specifically for correct performance under pain.

The dACC showed a broadly similar pattern, although individual trial-type effects did not survive FDR correction, consistent with the dACC monitoring the need for control and signalling when resources should be deployed[35; 36]. Coupling between aIN and dACC, mediated partly by von Economo neurons[22; 30], may enable trial-by-trial coordination. The whole-brain analysis also identified a cluster in the right supramarginal gyrus which is implicated in attentional reorienting and task-set maintenance[6], potentially reflecting redirection of attention to the task after momentary capture by pain. A left middle frontal gyrus cluster was also observed for correct NoGo trials. However, as it lay outside our *a priori* regions and the interaction contrast, we do not interpret it further, but recruitment under pain may not be confined to the salience network.

No clusters emerged for incorrect Go trials, and Go incorrect activation was non-significant in both regions, which is consistent with recruitment specific to successful performance: that is, when an error occurs, additional resources are not deployed. The reverse reading remains tenable, however: trial-level fluctuations in arousal or engagement may precede, and produce, both the elevated activity and the correct response.

### dACC recruitment and motivational maintenance

The most robust brain-behaviour associations involved the dACC and subjective state rather than performance. Greater High Force > Low Force dACC activation during Go trials was associated with smaller decreases in motivation and smaller increases in fatigue, whereas no associations with accuracy or reaction time survived correction. This suggests dACC recruitment may primarily serve motivational maintenance, consistent with sustained engagement and attenuated fatigue, rather than directly enhancing sensitivity or accuracy. This aligns with accounts of the dACC evaluating the expected value of control[36], sustaining effortful extended behaviour[11], and of fatigue arising from cost-benefit computations governing continued effort[25]. Conceptualised as a precision motivational control signal directing behaviour away from harm[34], pain urges withdrawal while the task demands engagement. The dACC may resolve this conflict, maintaining the state that permits regions such as the aIN to operate effectively. Such accounts may reconcile discordant findings. Studies finding performance preserved[23; 31] may reflect successful motivational maintenance, whereas those finding impairment[5] may involve tasks exceeding available resources.

### Compensatory recruitment was not associated with reported pain intensity

Regional activation was unrelated to force-related change in pain ratings, indicating that greater activation did not simply reflect more intense pain. Recruitment instead appears to represent a state-level shift in cognitive control engaged when tonic pain is present. This converges with evidence that tonic pain produces qualitatively distinct neural representations from phasic pain. For example, the Tonic Pain Signature is characterised by between-network connectivity changes distinct from intensity-graded phasic responses, resembling the representation of clinical low back pain[15].

### Clinical implications

The compensatory pattern observed here could represent a candidate neural signature of cognitive resilience to pain, whose failure is a potential mechanism for cognitive impairment in chronic pain[1; 4; 24], in line with evidence implicating salience-network dysfunction in cognitive and affective deficits[29]. This maps onto high-impact chronic pain, distinguished by activity limitation including cognitive impairment[27]. Given the motivational deficits, fatigue, and apathy of high-impact states, cognitive deficits in chronic pain may partly reflect motivational exhaustion (i.e. failure to sustain the effortful control required to compensate) rather than, or in addition to, direct attentional impairment. Longitudinal studies of whether recruitment diminishes with this transition would test this directly.

The DLPFC, frequently implicated in keeping pain ’out of mind’ and in sustaining task priorities against pain-related interference[2; 19; 32; 40], was notably less engaged. Within the *a priori* bilateral DLPFC ROI no voxels survived correction and no mask-average contrast survived FDR, although the pattern was directionally consistent with, at roughly half the magnitude of, the salience-network effects. Reliable compensatory recruitment was thus confined to the salience network, suggesting that sustained attention under tonic pain in this task was maintained through salience-driven resource allocation rather than generalised executive upregulation. We note, however, that the strongest sub-threshold DLPFC effect involved successful inhibition (NoGo correct, d = 0.42), an effect size at the limit of this study’s sensitivity (80% power at dz = 0.44), and so a smaller, demand-specific DLPFC contribution cannot be excluded.

### Limitations

First, the cross-sectional design limits causal inference. In this reading, “compensation” is an interpretation of a correlational interaction. Because neural recruitment did not predict performance across individuals, deployed resources cannot be distinguished from preceding states of arousal or engagement, although we believe the motivational associations favour the former. Second, findings from healthy volunteers may not generalise to clinical populations. Third, the NVT imposes modest demands and compensation may fail for harder tasks or other domains, consistent with bidirectional pain-cognition competition under 3-back load[5] and selective disruption of executive multi-cue control[23]. Fourth, Order × Condition interactions for reaction time and fatigue suggest possible carry-over effects. Fifth, BOLD fMRI may be suboptimal for tonic activity. Other modalities such as arterial spin labelling may better capture slow, state-level changes[13]. Sixth, brain-behaviour correlations involved many tests, cluster-defining effect sizes are not selection-independent, and surviving associations are hypothesis-generating. Finally, connectivity analyses would clarify how compensatory regions communicate. For example, cingulo-frontal-periaqueductal grey connectivity emerges only when pain is combined with cognitive engagement[40], and similar condition-specific changes may underlie the recruitment observed here.

## Conclusions

Tonic mechanical pain did not impair sustained attention but was associated with salience-network recruitment specifically during successful performance. dACC recruitment tracked preserved motivation and attenuated fatigue rather than performance or pain intensity, suggesting a motivational-maintenance contribution, and recruitment did not scale with perceived intensity, consistent with a state-level shift in cognitive control. These findings are consistent with an active neural basis for cognitive resilience under experimental pain. Whether its failure contributes to cognitive dysfunction in chronic pain merits investigation, as do the predictions that recruitment should rise with load until capacity is exceeded[28] and that aIN switching[37] drives dACC engagement.

## Acknowledgements

We thank the radiography team at the Oxford Centre for Integrative Neuroimaging (OxCIN) for their expert support in MRI data acquisition and participant care, and all participants who took part in the study. We are particularly grateful to Sebastian Rieger for his expertise and generous assistance in designing and building the custom holder used to mount the PinPrick stimulator in this study.

## Data Sharing

All data are available upon reasonable request to the corresponding author. Analysis code is available on request.

## Author Contributions

EK, DH, and BS conceived the plan. EK performed the analysis and drafted the manuscript. EK and DH directly accessed and verified the data. All authors approved the final version of the manuscript.

## References

[1] Baker KS, Georgiou-Karistianis N, Gibson SJ, Giummarra MJ. Optimising cognitive function in persons with chronic pain. Clinical Psychology Review 2017;51:168–178.

[2] Bantick SJ, Wise RG, Ploghaus A, Clare S, Smith SM, Tracey I. Imaging how attention modulates pain in humans using functional MRI. Brain 2002;125(2):310–319.

[3] Benjamini Y, Hochberg Y. Controlling the false discovery rate: a practical and powerful approach to multiple testing. Journal of the Royal statistical society: series B (Methodological) 1995;57(1):289–300.

[4] Berryman C, Stanton TR, Bowering KJ, Tabor A, McFarlane A, Moseley GL. Do people with chronic pain have impaired executive function? A meta-analytical review. Clinical Psychology Review 2014;34(7):563–579.

[5] Buhle J, Wager TD. Performance-dependent inhibition of pain by an executive working memory task. Pain 2010;149(1):19–26.

[6] Corbetta M, Shulman GL. Control of goal-directed and stimulus-driven attention in the brain. Nature Reviews Neuroscience 2002;3(3):201–215.

[7] Crombez G, Eccleston C, Baeyens F, Eelen P. When somatic information threatens, catastrophic thinking enhances attentional interference. Pain 1998;75(2-3):187–198.

[8] Deen B, Pitskel NB, Pelphrey KA. Three Systems of Insular Functional Connectivity Identified with Cluster Analysis. Cerebral Cortex 2010;21(7):1498–1506.

[9] Dosenbach NU, Fair DA, Miezin FM, Cohen AL, Wenger KK, Dosenbach RA, Fox MD, Snyder AZ, Vincent JL, Raichle ME, Schlaggar BL, Petersen SE. Distinct brain networks for adaptive and stable task control in humans. Proc Natl Acad Sci U S A 2007;104(26):11073–11078.

[10] Eccleston C, Crombez G. Pain demands attention: A cognitive–affective model of the interruptive function of pain. Psychological Bulletin 1999;125(3):356–366.

[11] Holroyd CB, Yeung N. Motivation of extended behaviors by anterior cingulate cortex. Trends in Cognitive Sciences 2012;16(2):122–128.

[12] Kelleher EM, Lange F, Wanigasekera V, Rathod-Mistry T, Nichols T, Seymour B, Tracey I, Segerdahl AR, Irani A. Brain signatures of nociplastic pain: Fibromyalgia Index and descending modulation at population level. Brain 2025.

[13] Kim J, Whyte J, Wang J, Rao H, Tang KZ, Detre JA. Continuous ASL perfusion fMRI investigation of higher cognition: quantification of tonic CBF changes during sustained attention and working memory tasks. NeuroImage 2006;31(1):376–385.

[14] Kucyi A, Davis KD. The dynamic pain connectome. Trends Neurosci 2015;38(2):86–95.

[15] Lee J-J, Kim HJ, Čeko M, Park B-y, Lee SA, Park H, Roy M, Kim S-G, Wager TD, Woo C-W. A neuroimaging biomarker for sustained experimental and clinical pain. Nature Medicine 2021;27(1):174–182.

[16] Legrain V, Iannetti GD, Plaghki L, Mouraux A. The pain matrix reloaded: a salience detection system for the body. Prog Neurobiol 2011;93(1):111–124.

[17] Legrain V, Van Damme S, Eccleston C, Davis KD, Seminowicz DA, Crombez G. A neurocognitive model of attention to pain: behavioral and neuroimaging evidence. Pain 2009;144(3):230–232.

[18] Lieberman MD, Eisenberger NI. The dorsal anterior cingulate cortex is selective for pain: results from large-scale reverse inference. Proceedings of the National Academy of Sciences of the United States of America 2015;112(49):15250–15255.

[19] Lorenz J, Minoshima S, Casey KL. Keeping pain out of mind: the role of the dorsolateral prefrontal cortex in pain modulation. Brain 2003;126(5):1079–1091.

[20] Medina S, Hughes SW. A novel investigation of an in-scanner alternative to the cold pressor test in healthy individuals. Human Brain Mapping 2025;46(11):e70291.

[21] Menon V. Insular cortex: A hub for saliency, cognitive control, and interoceptive processing. Reference Module in Neuroscience and Biobehavioral Psychology: Elsevier, 2024.

[22] Menon V, Uddin LQ. Saliency, switching, attention and control: a network model of insula function. Brain Structure and Function 2010;214(5-6):655–667.

[23] Moore DJ, Keogh E, Eccleston C. The interruptive effect of pain on attention. Quarterly Journal of Experimental Psychology 2012;65(3):565–586.

[24] Moriarty O, McGuire BE, Finn DP. The effect of pain on cognitive function: a review of clinical and preclinical research. Progress in Neurobiology 2011;93(3):385–404.

[25] Müller T, Apps MAJ. Motivational fatigue: A neurocognitive framework for the impact of effortful exertion on subsequent motivation. Neuropsychologia 2019;123:141–151.

[26] Petrovic P, Petersson KM, Ghatan PH, Stone-Elander S, Ingvar M. Pain-related cerebral activation is altered by a distracting cognitive task. Pain 2000;85(1-2):19–30.

[27] Pitcher MH, Von Korff M, Bushnell MC, Porter L. Prevalence and Profile of High-Impact Chronic Pain in the United States. J Pain 2019;20(2):146–160.

[28] Reuter-Lorenz PA, Cappell KA. Neurocognitive Aging and the Compensation Hypothesis. Current Directions in Psychological Science 2008;17(3):177–182.

[29] Schimmelpfennig J, Topczewski J, Zajkowski W, Jankowiak-Siuda K. The role of the salience network in cognitive and affective deficits. Front Hum Neurosci 2023;17:1133367.

[30] Seeley WW, Menon V, Schatzberg AF, Keller J, Glover GH, Kenna H, Reiss AL, Greicius MD. Dissociable intrinsic connectivity networks for salience processing and executive control. Journal of Neuroscience 2007;27(9):2349–2356.

[31] Seminowicz DA, Davis KD. Interactions of pain intensity and cognitive load: the brain stays on task. Cerebral Cortex 2007;17(6):1412–1422.

[32] Seminowicz DA, Davis KD. Pain enhances functional connectivity of a brain network evoked by performance of a cognitive task. J Neurophysiol 2007;97(5):3651–3659.

[33] Seminowicz DA, Mikulis DJ, Davis KD. Cognitive modulation of pain-related brain responses depends on behavioral strategy. Pain 2004;112(1-2):48–58.

[34] Seymour B. Pain: A Precision Signal for Reinforcement Learning and Control. Neuron 2019;101(6):1029–1041.

[35] Shackman AJ, Salomons TV, Slagter HA, Fox AS, Winter JJ, Davidson RJ. The integration of negative affect, pain and cognitive control in the cingulate cortex. Nature Reviews Neuroscience 2011;12(3):154–167.

[36] Shenhav A, Botvinick MM, Cohen JD. The expected value of control: an integrative theory of anterior cingulate cortex function. Neuron 2013;79(2):217–240.

[37] Sridharan D, Levitin DJ, Menon V. A critical role for the right fronto-insular cortex in switching between central-executive and default-mode networks. Proceedings of the National Academy of Sciences of the United States of America 2008;105(34):12569–12574.

[38] Tracey I, Mantyh PW. The cerebral signature for pain perception and its modulation. Neuron 2007;55(3):377–391.

[39] Uddin LQ. Salience processing and insular cortical function and dysfunction. Nat Rev Neurosci 2015;16(1):55–61.

[40] Valet M, Sprenger T, Boecker H, Willoch F, Rummeny E, Conrad B, Erhard P, Tolle TR. Distraction modulates connectivity of the cingulo-frontal cortex and the midbrain during pain—an fMRI analysis. Pain 2004;109(3):399–408.

[41] Van Damme S, Crombez G, Eccleston C. Retarded disengagement from pain cues: the effects of pain catastrophizing and pain expectancy. Pain 2002;100(1-2):111–118.

[42] Vogt BA, Berger GR, Derbyshire SW. Structural and functional dichotomy of human midcingulate cortex. Eur J Neurosci 2003;18(11):3134–3144.

[43] Wager TD, Atlas LY, Lindquist MA, Roy M, Woo C-W, Kross E. An fMRI-based neurologic signature of physical pain. New England Journal of Medicine 2013;368(15):1388–1397.

[44] Zhao S, Martin EM, Reuken PA, Scholcz A, Ganse-Dumrath A, Srowig A, Utech I, Kozik V, Radscheidt M, Brodoehl S. Long COVID is associated with severe cognitive slowing: a multicentre cross-sectional study. EClinicalMedicine 2024;68.

