## Supplementary Materials for "Preserved sustained attention and salience network recruitment during tonic mechanical pain"

Kelleher et al. — Supplementary Materials

### Contents


Supplementary Table 1. Effects of condition order on primary outcomes
Supplementary Table 2. Participant demographic and baseline characteristics
Supplementary Table 3. Self-reported pain, fatigue, and motivation by condition
Supplementary Table 4. Correlations between baseline characteristics and task performance
Supplementary Table 5. Cross-level moderation of the pain–performance relationship
Supplementary Table 6. Trial-level mixed-effects models of reaction time and commission errors
Supplementary Table 7. Within-person and between-person pain effects on task performance
Supplementary Table 8. Whole-brain clusters for the base model (Model 1)
Supplementary Table 9. Speed–accuracy and re-specified within-person pain models
Supplementary Table 10. Bilateral DLPFC ROI (a priori): mask-average effect sizes
Supplementary Figures 1–9

**Supplementary Table 1.** Effects of condition order on primary outcomes. Results of analyses testing whether starting condition (High Force-first vs. Low Force-first) affected task performance and subjective ratings. Values are p-values. Starting condition did not significantly affect sensitivity, accuracy, or pain ratings; Order × Condition interactions were observed for reaction time ($p = 0.004$) and fatigue ($p < 0.001$). $N = 43$.

| Outcome | Order (main) | Condition (main) | Order x Condition |
| --- | --- | --- | --- |
| Sensitivity ($d'$) | 0.525 | 0.248 | 0.145 |
| Accuracy (%) | 0.209 | 0.269 | 0.353 |
| Reaction time (ms) | 0.381 | 0.412 | 0.004 |
| Pain intensity | 0.742 | <.001 | 0.311 |
| Fatigue | 0.749 | 0.115 | <.001 |

**Supplementary Table 2.** Participant demographic and baseline characteristics. Demographic variables and baseline questionnaire scores (PHQ-9, GAD-7, STAI-State, STAI-Trait, PSQI, ISI, Chalder Fatigue Scale, PCS, BC-CCI) for the analysed sample. Values are mean (SD) [range] or n (%) as appropriate. There were no significant sex differences in demographic characteristics, baseline pain ratings, or questionnaire scores (all $p > 0.05$). $N = 43$.

| Variable | Value | Category |
| --- | --- | --- |
| Age, years | 31.2 (11.0) [18-61] | Demographics |
| Sex: Female, n (%) | 28 (65.1%) | Demographics |
| Sex: Male, n (%) | 15 (34.9%) | Demographics |
| Education: University+, n (%) | 37 (86.0%) | Demographics |
| PHQ-9 (0-27) | 3.6 (4.3) | Mood |
| PHQ-9 ≥ 10 (moderate+), n (%) | 5 (11.6%) | Mood |
| GAD-7 (0-21) | 3.0 (4.4) | Anxiety |
| GAD-7 ≥ 10 (moderate+), n (%) | 5 (11.6%) | Anxiety |
| STAI-State (20-80) | 33.7 (9.0) | Anxiety |
| STAI-Trait (20-80) | 36.8 (11.9) | Anxiety |
| PSQI global (0-21) | 7.9 (2.7) | Sleep |
| PSQI >5 (poor sleep), n (%) | 35 (81.4%) | Sleep |
| ISI (0-28) | 4.6 (4.3) | Sleep |
| Chalder Fatigue, Likert (0-30) | 9.7 (4.1) | Fatigue |
| PCS total (0-52) | 8.7 (8.7) | Pain-related |
| BC-CCI (0-18) | 0.0 (0.0) | Cognitive complaints |

**Supplementary Table 3.** Descriptive statistics for self-reported pain, fatigue, and motivation by condition. Mean (SD), median, and range of block-level pain intensity, fatigue, and motivation ratings (0–10 scales) during Low Force and High Force blocks, with paired-samples t-tests for the High Force − Low Force difference. $N = 43$.

| Measure | Low Force M (SD) | Low Force median [range] | High Force M (SD) | High Force median [range] | High vs Low |
|---|---|---|---|---|---|
| Fatigue | 4.65 (2.66) | 5.0 [0-10] | 4.89 (2.43) | 5.0 [0-10] | $t(42) = 1.26$, $p = 0.213$ |
| Motivation | 5.30 (2.69) | 5.0 [0-10] | 5.49 (2.62) | 6.0 [0-10] | $t(42) = 1.28$, $p = 0.209$ |
| Pain | 0.96 (1.49) | 0.0 [0-8] | 4.96 (2.40) | 5.0 [0-10] | $t(42) = 13.54$, $p < .001$ |

**Supplementary Table 4.** Correlations between baseline characteristics and task performance. Pearson correlations between baseline questionnaire scores and overall task-performance measures (accuracy, sensitivity, median reaction time) and force-related performance change scores. No correlation survived FDR correction; the largest uncorrected associations were between pain catastrophising (PCS) and overall accuracy ($r = -0.39$, $p = 0.011$) and sensitivity ($r = -0.38$, $p = 0.015$). $N = 40$–$43$.

| Predictor | Outcome | n | r | 95% CI | p | p_FDR |
|---|---|---|---|---|---|---|
| PHQ-9 (Depression) | Mean accuracy (%) | 43 | -0.118 | [-0.404, 0.189] | 0.4523 | 0.724 |
| PHQ-9 (Depression) | Mean RT (ms) | 43 | -0.08 | [-0.371, 0.226] | 0.6111 | 0.8731 |
| PHQ-9 (Depression) | Mean d' | 43 | -0.039 | [-0.336, 0.264] | 0.8033 | 0.8784 |
| PHQ-9 (Depression) | Δ Accuracy | 43 | -0.178 | [-0.454, 0.13] | 0.2542 | 0.4971 |
| PHQ-9 (Depression) | Δ RT | 43 | 0.159 | [-0.148, 0.439] | 0.3075 | 0.4776 |
| PHQ-9 (Depression) | Δ d' | 43 | 0.016 | [-0.286, 0.315] | 0.9178 | 0.9178 |
| GAD-7 (Anxiety) | Mean accuracy (%) | 43 | -0.241 | [-0.505, 0.064] | 0.1199 | 0.5806 |
| GAD-7 (Anxiety) | Mean RT (ms) | 43 | -0.035 | [-0.332, 0.268] | 0.8227 | 0.9141 |
| GAD-7 (Anxiety) | Mean d' | 43 | -0.183 | [-0.459, 0.124] | 0.2391 | 0.8784 |
| GAD-7 (Anxiety) | Δ Accuracy | 43 | -0.194 | [-0.467, 0.113] | 0.2129 | 0.4971 |
| GAD-7 (Anxiety) | Δ RT | 43 | 0.165 | [-0.143, 0.443] | 0.2912 | 0.4776 |
| GAD-7 (Anxiety) | Δ d' | 43 | -0.101 | [-0.389, 0.206] | 0.52 | 0.9178 |
| STAI-State | Mean accuracy (%) | 40 | -0.09 | [-0.391, 0.228] | 0.5792 | 0.724 |
| STAI-State | Mean RT (ms) | 40 | 0.115 | [-0.204, 0.412] | 0.479 | 0.8731 |
| STAI-State | Mean d' | 40 | -0.025 | [-0.334, 0.289] | 0.8784 | 0.8784 |
| STAI-State | Δ Accuracy | 40 | 0.169 | [-0.151, 0.456] | 0.2983 | 0.4971 |
| STAI-State | Δ RT | 40 | 0.223 | [-0.095, 0.5] | 0.1659 | 0.4776 |
| STAI-State | Δ d' | 40 | 0.223 | [-0.095, 0.5] | 0.1671 | 0.6908 |
| STAI-Trait | Mean accuracy (%) | 43 | -0.211 | [-0.481, 0.095] | 0.1742 | 0.5806 |
| STAI-Trait | Mean RT (ms) | 43 | 0.061 | [-0.244, 0.355] | 0.6994 | 0.8743 |
| STAI-Trait | Mean d' | 43 | -0.126 | [-0.411, 0.181] | 0.4208 | 0.8784 |
| STAI-Trait | Δ Accuracy | 43 | -0.06 | [-0.354, 0.245] | 0.7037 | 0.7819 |
| STAI-Trait | Δ RT | 43 | 0.094 | [-0.212, 0.384] | 0.5489 | 0.6098 |
| STAI-Trait | Δ d' | 43 | 0.046 | [-0.258, 0.341] | 0.772 | 0.9178 |
| PSQI (Sleep quality) | Mean accuracy (%) | 43 | -0.141 | [-0.423, 0.167] | 0.3679 | 0.724 |
| PSQI (Sleep quality) | Mean RT (ms) | 43 | -0.158 | [-0.437, 0.15] | 0.313 | 0.7826 |
| PSQI (Sleep quality) | Mean d' | 43 | -0.068 | [-0.361, 0.237] | 0.6628 | 0.8784 |
| PSQI (Sleep quality) | Δ Accuracy | 43 | -0.171 | [-0.448, 0.136] | 0.2725 | 0.4971 |
| PSQI (Sleep quality) | Δ RT | 43 | 0.263 | [-0.04, 0.522] | 0.0879 | 0.4396 |
| PSQI (Sleep quality) | Δ d' | 43 | -0.088 | [-0.378, 0.218] | 0.5741 | 0.9178 |
| ISI (Insomnia) | Mean accuracy (%) | 43 | -0.126 | [-0.411, 0.181] | 0.421 | 0.724 |
| ISI (Insomnia) | Mean RT (ms) | 43 | -0.082 | [-0.373, 0.224] | 0.6021 | 0.8731 |
| ISI (Insomnia) | Mean d' | 43 | -0.075 | [-0.367, 0.23] | 0.6315 | 0.8784 |
| ISI (Insomnia) | Δ Accuracy | 43 | -0.068 | [-0.361, 0.237] | 0.6627 | 0.7819 |
| ISI (Insomnia) | Δ RT | 43 | 0.137 | [-0.171, 0.42] | 0.3821 | 0.4776 |
| ISI (Insomnia) | Δ d' | 43 | -0.046 | [-0.341, 0.258] | 0.7709 | 0.9178 |
| Chalder (Fatigue) | Mean accuracy (%) | 43 | -0.064 | [-0.357, 0.241] | 0.6856 | 0.7618 |
| Chalder (Fatigue) | Mean RT (ms) | 43 | 0.006 | [-0.295, 0.306] | 0.9695 | 0.9695 |
| Chalder (Fatigue) | Mean d' | 43 | -0.089 | [-0.379, 0.217] | 0.5692 | 0.8784 |
| Chalder (Fatigue) | Δ Accuracy | 43 | -0.205 | [-0.476, 0.101] | 0.1869 | 0.4971 |
| Chalder (Fatigue) | Δ RT | 43 | 0.29 | [-0.012, 0.543] | 0.0594 | 0.4396 |
| Chalder (Fatigue) | Δ d' | 43 | 0.017 | [-0.285, 0.316] | 0.9139 | 0.9178 |
| PCS (Catastrophising) | Mean accuracy (%) | 41 | -0.394 | [-0.626, -0.099] | 0.0108 | 0.1076 |
| PCS (Catastrophising) | Mean RT (ms) | 41 | 0.286 | [-0.024, 0.545] | 0.0701 | 0.2337 |
| PCS (Catastrophising) | Mean d' | 41 | -0.378 | [-0.614, -0.08] | 0.0148 | 0.1476 |
| PCS (Catastrophising) | Δ Accuracy | 41 | -0.032 | [-0.336, 0.278] | 0.8424 | 0.8424 |

| Predictor | Outcome | n | r | 95% CI | p | p_FDR |
|---|---|---|---|---|---|---|
| PCS (Catastrophising) | Δ RT | 41 | 0.177 | [-0.138, 0.46] | 0.2671 | 0.4776 |
| PCS (Catastrophising) | Δ d' | 41 | -0.157 | [-0.443, 0.158] | 0.3267 | 0.8168 |
| Age | Mean accuracy (%) | 43 | -0.091 | [-0.381, 0.215] | 0.5612 | 0.724 |
| Age | Mean RT (ms) | 43 | 0.294 | [-0.007, 0.546] | 0.0554 | 0.2337 |
| Age | Mean d' | 43 | -0.045 | [-0.341, 0.259] | 0.7752 | 0.8784 |
| Age | Δ Accuracy | 43 | 0.163 | [-0.145, 0.441] | 0.2972 | 0.4971 |
| Age | Δ RT | 43 | -0.031 | [-0.328, 0.272] | 0.8431 | 0.8431 |
| Age | Δ d' | 43 | 0.243 | [-0.062, 0.506] | 0.1167 | 0.6908 |
| Education (ordinal) | Mean accuracy (%) | 43 | 0.034 | [-0.269, 0.331] | 0.8268 | 0.8268 |
| Education (ordinal) | Mean RT (ms) | 43 | 0.32 | [0.022, 0.566] | 0.0362 | 0.2337 |
| Education (ordinal) | Mean d' | 43 | 0.054 | [-0.251, 0.349] | 0.7317 | 0.8784 |
| Education (ordinal) | Δ Accuracy | 43 | 0.146 | [-0.162, 0.427] | 0.3511 | 0.5015 |
| Education (ordinal) | Δ RT | 43 | -0.145 | [-0.427, 0.162] | 0.3528 | 0.4776 |
| Education (ordinal) | Δ d' | 43 | 0.196 | [-0.111, 0.469] | 0.2072 | 0.6908 |

**Supplementary Table 5.** Cross-level moderation of the pain–performance relationship by baseline characteristics. Fixed-effects results from linear mixed-effects models testing whether baseline questionnaire scores moderated the within-person pain × condition effect on accuracy. Est (SE) are the estimate and standard error for the two-way (moderator × within-person pain) and three-way (moderator × within-person pain × condition) interaction terms. No interaction survived FDR correction (all $p\_FDR \geq 0.17$). $N = 43$.

| Moderator | 2-way Est (SE) | t | p | p_FDR | 3-way Est (SE) | t | p | p_FDR |
| --- | --- | --- | --- | --- | --- | --- | --- | --- |
| PHQ-9 (Depression) | -0.7512 (0.525) | -1.4308 | 0.1529 | 0.3179 | 0.8125 (0.404) | 2.011 | 0.0447 | 0.1783 |
| GAD-7 (Anxiety) | -0.8194 (0.5249) | -1.561 | 0.1189 | 0.3179 | 0.5763 (0.3906) | 1.4757 | 0.1405 | 0.2342 |
| STAI-State | 0.7289 (0.5456) | 1.336 | 0.182 | 0.3179 | 0.8341 (0.452) | 1.8454 | 0.0654 | 0.1783 |
| STAI-Trait | -0.2523 (0.5256) | -0.4801 | 0.6313 | 0.7014 | 0.7526 (0.4167) | 1.8062 | 0.0713 | 0.1783 |
| PSQI (Sleep quality) | -0.7234 (0.5251) | -1.3777 | 0.1687 | 0.3179 | 0.1318 (0.3722) | 0.3541 | 0.7234 | 0.7557 |
| ISI (Insomnia) | -0.2893 (0.5256) | -0.5505 | 0.5821 | 0.7014 | 0.1259 (0.4044) | 0.3113 | 0.7557 | 0.7557 |
| Chalder (Fatigue) | -0.8673 (0.5248) | -1.6525 | 0.0988 | 0.3179 | 0.7882 (0.4364) | 1.806 | 0.0713 | 0.1783 |
| PCS (Catastrophising) | -0.1247 (0.5398) | -0.231 | 0.8173 | 0.8173 | 0.509 (0.4522) | 1.1257 | 0.2608 | 0.3726 |
| Age | 0.6877 (0.5251) | 1.3095 | 0.1907 | 0.3179 | 0.2935 (0.4916) | 0.5971 | 0.5506 | 0.6883 |
| Education (ordinal) | 0.616 (0.5253) | 1.1728 | 0.2412 | 0.3446 | -0.8749 (0.5778) | -1.5143 | 0.1304 | 0.2342 |

**Supplementary Table 6.** Trial-level mixed-effects models of reaction time and commission errors. Fixed-effects estimates from trial-level models testing condition and within-block trial-position effects: (i) a linear mixed model of log-transformed correct-Go reaction time, and (ii) a logistic mixed model of commission errors, each with condition × trial-position fixed effects and random intercepts and slopes for participants. Neither model showed a significant effect of condition or a condition × trial-position interaction. Test statistics are t (Satterthwaite) for the linear model and z for the logistic model.

| Model | Term | Estimate | SE | t / z | p |
| --- | --- | --- | --- | --- | --- |
| log(RT), Go-correct | Force (High vs Low) | 0.009 | 0.0062 | 1.45 | 0.146 |
| log(RT), Go-correct | Trial index | -0.0065 | 0.0052 | -1.25 | 0.212 |
| log(RT), Go-correct | Force × Trial index | 0.0057 | 0.0036 | 1.58 | 0.114 |
| Commission error (logistic) | Force (High vs Low) | -0.0381 | 0.0553 | -0.69 | 0.491 |
| Commission error (logistic) | Trial index | 0.0435 | 0.0212 | 2.05 | 0.041 |
| Commission error (logistic) | Force × Trial index | -0.0261 | 0.0232 | -1.12 | 0.261 |

**Supplementary Table 7.** Within-person and between-person pain effects on task performance (original specification). Fixed-effects parameters from linear mixed-effects models of accuracy and reaction time, with pain intensity decomposed into within-person (block rating minus participant mean) and between-person (participant mean) components, condition, and their interactions. The within-person pain × condition interaction was non-significant for both accuracy ($\chi^2(1) = 0.75$, $p = 0.385$) and reaction time ($\chi^2(1) = 0.21$, $p = 0.644$). The $\chi^2$ statistics reported in this legend are from likelihood-ratio tests, whereas the table reports coefficient-level t statistics. A re-specified model centring pain within participant and condition gave the same conclusions (Supplementary Table 9). N = 43.

| Outcome | Term | Estimate | SE | t | p |
| --- | --- | --- | --- | --- | --- |
| Accuracy (%) | Within-person pain | 0.044 | 0.363 | 0.12 | 0.904 |
| Accuracy (%) | Condition (High Force) | 1.315 | 0.94 | 1.4 | 0.162 |
| Accuracy (%) | Between-person pain | -0.844 | 0.891 | -0.95 | 0.349 |
| Accuracy (%) | Within-person pain x Condition | -0.375 | 0.519 | -0.72 | 0.471 |
| Reaction time (ms) | Within-person pain | -3.051 | 2.176 | -1.4 | 0.164 |
| Reaction time (ms) | Condition (High Force) | 14.794 | 5.911 | 2.5 | 0.013 |
| Reaction time (ms) | Between-person pain | 9.064 | 4.31 | 2.1 | 0.041 |
| Reaction time (ms) | Within-person pain x Condition | 0.303 | 3.219 | 0.09 | 0.925 |

**Supplementary Table 8.** Whole-brain clusters for the base model (Model 1). Clusters surviving cluster-based correction (FLAME 1, $z > 3.1$, cluster $p < 0.05$) for the High Force > Low Force contrast by trial type, without covariate adjustment. The right anterior insula and dorsal ACC clusters of the Correct > Incorrect interaction were present in this base model, matching the covariate-adjusted primary analysis (Model 2; Table 2). Voxel extent, peak z, and MNI coordinates are reported for each cluster; anatomical labels from the Harvard–Oxford Cortical Structural Atlas.

| Trial type | Voxels | Cluster p | Peak region | Peak z | Peak x, y, z | COG region | COG x, y, z |
| --- | --- | --- | --- | --- | --- | --- | --- |
| Correct > Incorrect | 379 | 1.67E-06 | Insular Cortex (42%) | 4.19 | 42, 10, 0 | Frontal Operculum Cortex (15%) | 53, 15, 3 |
| Correct > Incorrect | 285 | 2.99E-05 | Paracingulate Gyrus (37%) | 4.39 | -8, 24, 30 | Paracingulate Gyrus (62%) | 0, 28, 36 |
| Correct > Incorrect | 94 | 0.0389 | Parietal Operculum Cortex (15%) | 3.83 | 60, -28, 30 | Parietal Operculum Cortex (22%) | 60, -26, 26 |
| Go correct | 1545 | 7.24E-15 | Insular Cortex (44%) | 6.01 | 38, -16, 16 | Central Opercular Cortex (52%) | 45, -6, 8 |
| Go correct | 942 | 1.62E-10 | Paracingulate Gyrus (22%) | 4.74 | 10, 42, 4 | Paracingulate Gyrus (44%) | 8, 45, 11 |
| Go correct | 174 | 0.00532 | Insular Cortex (82%) | 4.49 | -40, -8, 0 | Insular Cortex (67%) | -39, -3, -2 |
| NoGo correct | 184 | 0.00172 | Central Opercular Cortex (62%) | 4.66 | 52, -2, 4 | Central Opercular Cortex (65%) | 55, 2, 4 |
| NoGo correct | 140 | 0.00847 | Central Opercular Cortex (57%) | 4.64 | 40, -12, 16 | Central Opercular Cortex (72%) | 41, -14, 17 |
| NoGo incorrect | 116 | 0.0487 | Insular Cortex (52%) | 4.45 | 38, -16, 12 | Central Opercular Cortex (44%) | 43, -17, 14 |

**Supplementary Table 9.** Speed–accuracy and re-specified within-person pain models. (A1) Trial-level logistic mixed model of No-Go commission errors as a function of local response speed (log median reaction time of the preceding four correct Go trials), condition, and their interaction, adjusting for trial and block position. (A2) Block-level linear mixed model of accuracy on log median correct-Go reaction time × condition, unadjusted (raw) and adjusted for time on task (ToT). (A3) Participant-level correlation between force-related changes in median reaction time and accuracy. (B1/B2) Linear mixed models with pain centred within participant and condition (B2: High Force blocks only). Interaction terms and the High-Force-only slopes were tested by likelihood-ratio test (LRT; the Statistic column gives the LRT $\chi^2$ for these rows, and the Wald z or t statistic for main-effect rows, as appropriate); likelihood-ratio tests for the within-person slopes are reported in the main text. The speed–error relationship was strong in both conditions but did not differ between them (A1), and pain-related changes in speed were unrelated to changes in accuracy (A3); the block-level accuracy–speed coupling was somewhat steeper under High Force (A2). N = 42–43.

| Analysis | Term | Estimate | Statistic | p | Note |
| --- | --- | --- | --- | --- | --- |
| A1 NoGo commission (logistic GLMM) | log(local Go RT) main effect | -1.361 | -7.894 | <0.001 | OR per log-unit = 0.26 |
| A1 NoGo commission (logistic GLMM) | log(local Go RT) × condition (LRT) | -0.2718 | 2.21 | 0.137 | trade-off did not differ by force |
| A2 block accuracy (raw) | log(RT) main effect | 18.2217 | 5.783 | <0.001 | %-points per log-RT unit |
| A2 block accuracy (raw) | log(RT) × condition (LRT) | 7.5296 | 4.509 | 0.034 | |
| A2 block accuracy (ToT-adjusted) | log(RT) main effect | 14.8168 | 4.714 | <0.001 | |
| A2 block accuracy (ToT-adjusted) | log(RT) × condition (LRT) | 8.2281 | 5.541 | 0.019 | |
| A3 delta-RT vs delta-accuracy | Pearson r | 0.1773 | 1.154 | 0.255 | N = 43; 95% CI [-0.13, 0.45] |
| B1 Accuracy (%) | within-condition pain (within participant × condition) | 0.2655 | 0.571 | 0.573 | |
| B1 Accuracy (%) | within-condition pain × condition (LRT) | -0.6615 | 1.354 | 0.245 | |
| B2 Accuracy (%) (High Force only) | within-condition pain slope | -0.4373 | 0.973 | 0.324 | |
| B1 Reaction time (ms) | within-condition pain (within participant × condition) | -5.3716 | -1.525 | 0.134 | |
| B1 Reaction time (ms) | within-condition pain × condition (LRT) | 0.9331 | 0.057 | 0.811 | |
| B2 Reaction time (ms) (High Force only) | within-condition pain slope | -6.0569 | 2.887 | 0.089 | |

**Supplementary Table 10.** Bilateral DLPFC ROI: mask-average High Force − Low Force parameter-estimate differences by trial type. The bilateral DLPFC was examined as an a priori ROI using the published mask of Kelleher et al. (Brain 2025; Harvard–Oxford regions corresponding to Brodmann areas 8, 9, 46 and 9/46, 50% probability threshold, grey-matter-refined; 4,717 voxels), analysed identically to the right anterior insula and dorsal ACC. No voxels within the ROI survived TFCE FWE correction for the Correct > Incorrect (High Force > Low Force) contrast (minimum corrected $p = 0.058$, at a single right middle-frontal-gyrus voxel, MNI 38, 26, 44; reverse contrast all corrected $p > 0.99$), so values are means across the full anatomical mask, reported for completeness; they were not entered into the brain–behaviour analyses. Statistics are one-sample t-tests on the High Force − Low Force difference; $p_{FDR}$ denotes Benjamini–Hochberg correction across the eight trial-type contrasts. Outliers excluded ($|z| > 3$); $N$ = 40–42.

| Contrast | n | Diff M (SD) | t (df) | p | $p_{FDR}$ | Cohen's d |
| --- | --- | --- | --- | --- | --- | --- |
| Go correct | 41 | 20.993 (77.021) | 1.75 (40) | 0.089 | 0.177 | 0.27 |
| Go incorrect | 41 | 11.825 (77.717) | 0.97 (40) | 0.336 | 0.336 | 0.15 |
| NoGo correct | 42 | 50.629 (121.407) | 2.70 (41) | 0.010 | 0.080 | 0.42 |
| NoGo incorrect | 42 | 22.319 (124.220) | 1.16 (41) | 0.251 | 0.335 | 0.18 |
| Go > NoGo | 42 | -10.728 (51.068) | -1.36 (41) | 0.181 | 0.289 | -0.21 |
| Correct > Incorrect | 42 | 20.190 (64.750) | 2.02 (41) | 0.050 | 0.177 | 0.31 |
| Go correct > Go incorrect | 42 | 11.219 (68.452) | 1.06 (41) | 0.294 | 0.336 | 0.16 |
| NoGo correct > NoGo incorrect | 40 | 32.819 (113.674) | 1.83 (39) | 0.076 | 0.177 | 0.29 |

**Supplementary Figure 1.** Task-performance components did not differ by force condition. Signal-detection and response measures under Low Force and High Force blocks: (A) hit rate (TPR), (B) false-alarm rate (FPR), (C) correct-trial reaction time, (D) incorrect-trial reaction time, (E) reaction-time variability (coefficient of variation), and (F) response rate. No component differed significantly between conditions (all $p > .37$), indicating that preserved performance held across the full signal-detection profile rather than reflecting a trade-off between components. Violins show the distribution across participants; boxplots show median and interquartile range; grey lines connect individual participants. Panel annotations are computed from the participant-level values plotted in each panel and may differ marginally from the corresponding values in Table 1, which are based on within-condition block summaries. $N = 43$.

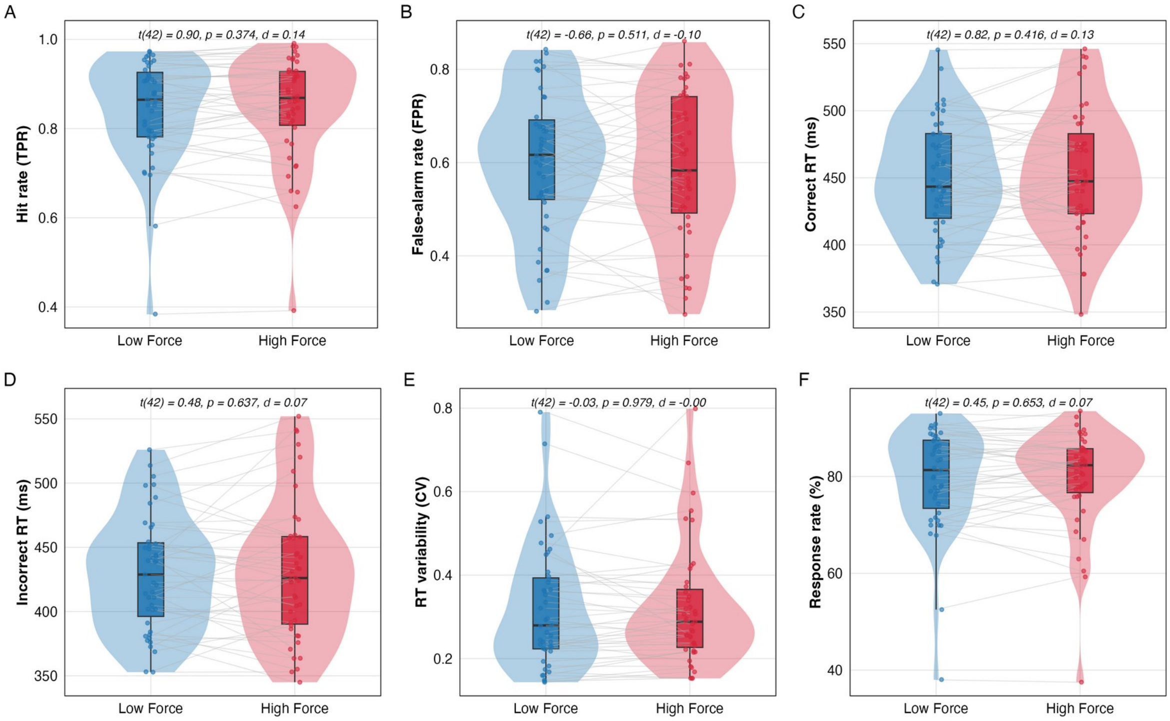

**Supplementary Figure 2.** Vigilance decrement across all performance measures. Change in task performance across block position within condition, for Low Force (blue) and High Force (red): (A) accuracy, (B) sensitivity ($d'$), (C) correct-trial reaction time, (D) false-alarm rate, (E) hit rate, and (F) reaction-time variability (coefficient of variation). Accuracy, sensitivity, correct reaction time, and false-alarm rate each showed a reliable change over time on task (all slope $p < .05$); critically, none of these decrements differed between conditions (all block × condition interactions $p > .37$). Points show group means ± 1 SEM at each within-condition block position; annotations give the decrement slope, its significance, and the block × condition interaction. $N = 43$.

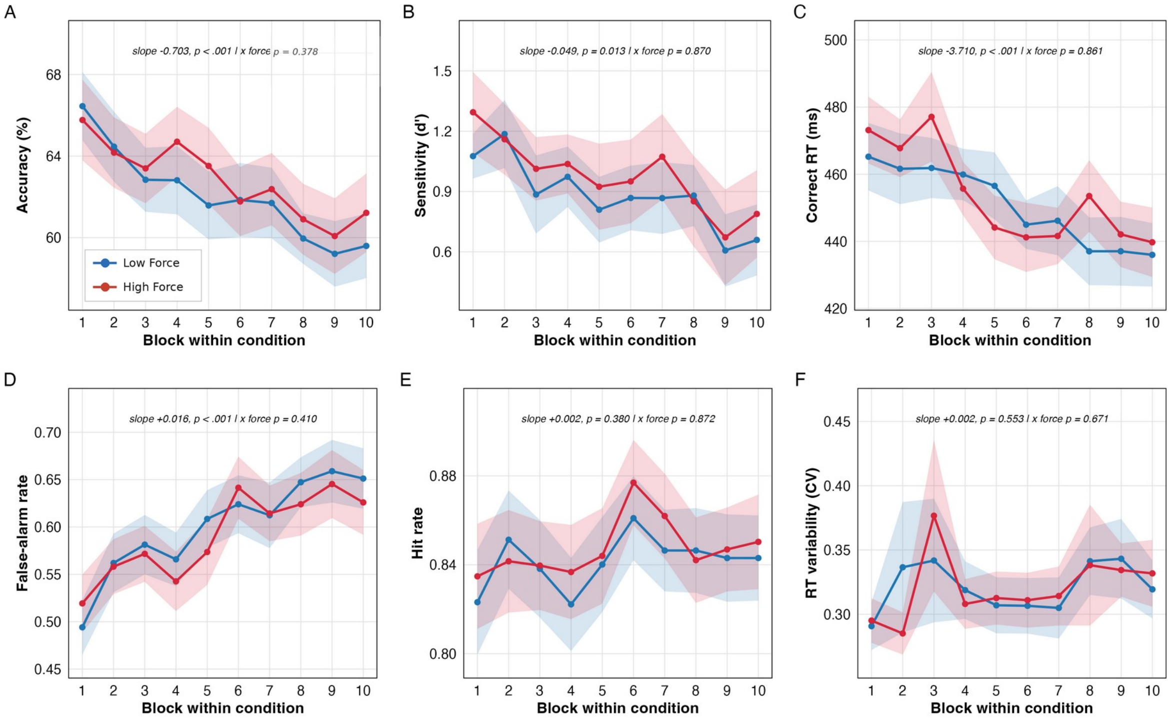

**Supplementary Figure 3.** Time-on-task drift within super-blocks did not differ by condition. Error rate (unweighted percentage of erroneous trials) across the five block positions within each super-block, for Low Force (grey) and High Force (red). Within-super-block drift was small and did not differ between conditions (block position × condition interaction $p = .534$), confirming that the Correct > Incorrect neural interaction is not confounded by systematic changes in performance over time on task. Points show within-subject means ± 1 SEM. $N = 42$.

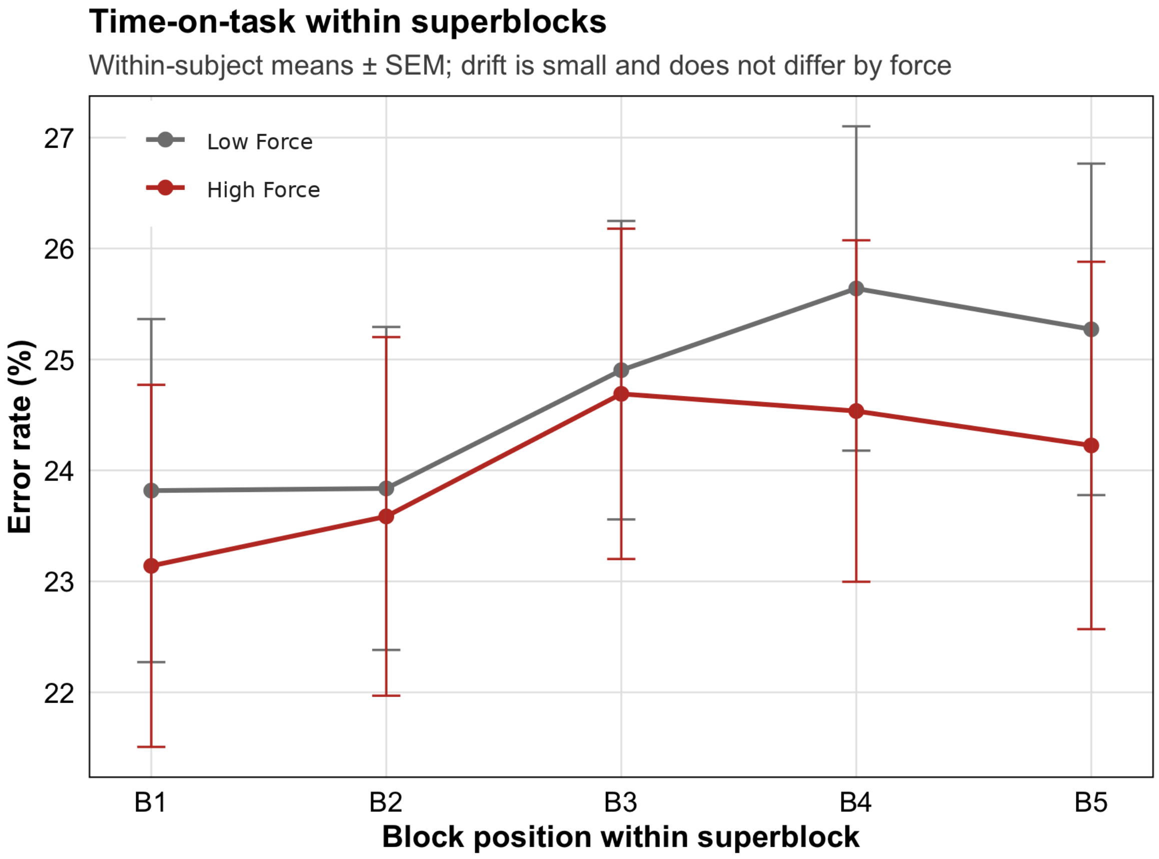

**Supplementary Figure 4.** Within-person pain intensity was not associated with task performance. Block-level (A) accuracy and (B) reaction time as a function of within-person pain intensity, for Low Force (blue) and High Force (red). The within-person pain × condition interaction was non-significant for both accuracy and reaction time under both the original specification shown here (pain centred on each participant’s overall mean: accuracy $\chi^2(1) = 0.75$, $p = 0.385$; reaction time $\chi^2(1) = 0.21$, $p = 0.644$) and a re-specification centring pain within participant and condition (accuracy $\chi^2(1) = 1.35$, $p = 0.245$; reaction time $\chi^2(1) = 0.06$, $p = 0.811$; Supplementary Table 9). Points show individual blocks; lines show model-predicted fixed-effect slopes. $N = 43$.

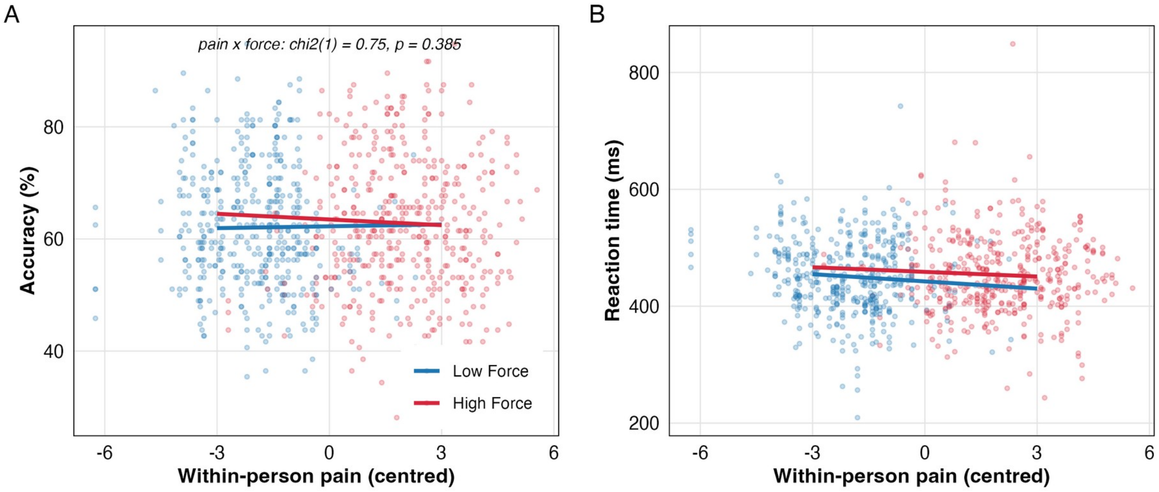

**Supplementary Figure 5.** ROI activation–behaviour associations by trial type: reaction time. Correlations between High Force − Low Force ROI activation and force-related change in reaction time, across all four trial types (columns) for the right anterior insula (top row) and dorsal ACC (bottom row). Correlation coefficients and uncorrected p-values are shown; panel annotations and significance symbols in Supplementary Figures 5–7 refer to uncorrected p-values (†$p < 0.10$, *$p < 0.05$, **$p < 0.01$, ***$p < 0.001$); FDR-corrected results are reported in Table 4 and in these legends. No association with reaction time survived FDR correction (Benjamini–Hochberg across the eight trial-type contrasts within each ROI; all $p\_FDR \geq 0.127$). Points show individual participants; lines show the OLS fit. $N = 41–42$.

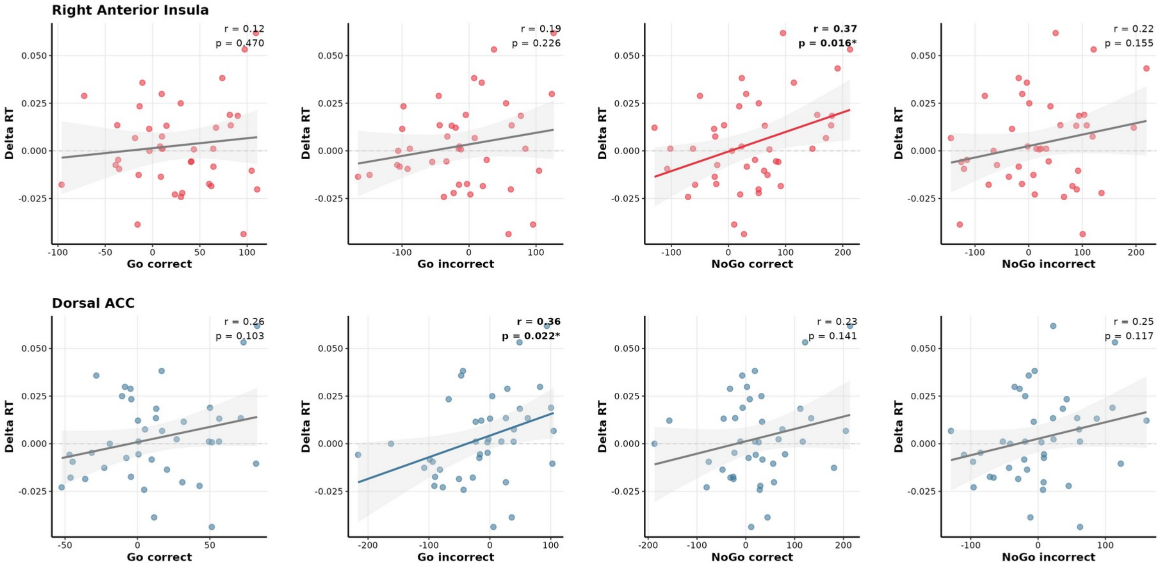

**Supplementary Figure 6.** ROI activation–behaviour associations by trial type: fatigue. As Supplementary Figure 5, for force-related change in fatigue. After FDR correction, the dorsal ACC associations for correct-Go ($r = -0.37$, $p\_FDR = 0.044$) and incorrect-Go ($r = -0.47$, $p\_FDR = 0.014$) trials survived; the right anterior insula correct-Go association did not ($r = -0.41$, $p\_FDR = 0.059$). The correct-Go associations shown in main Figure 5B are reproduced here alongside the full trial-type breakdown. N = 41–42.

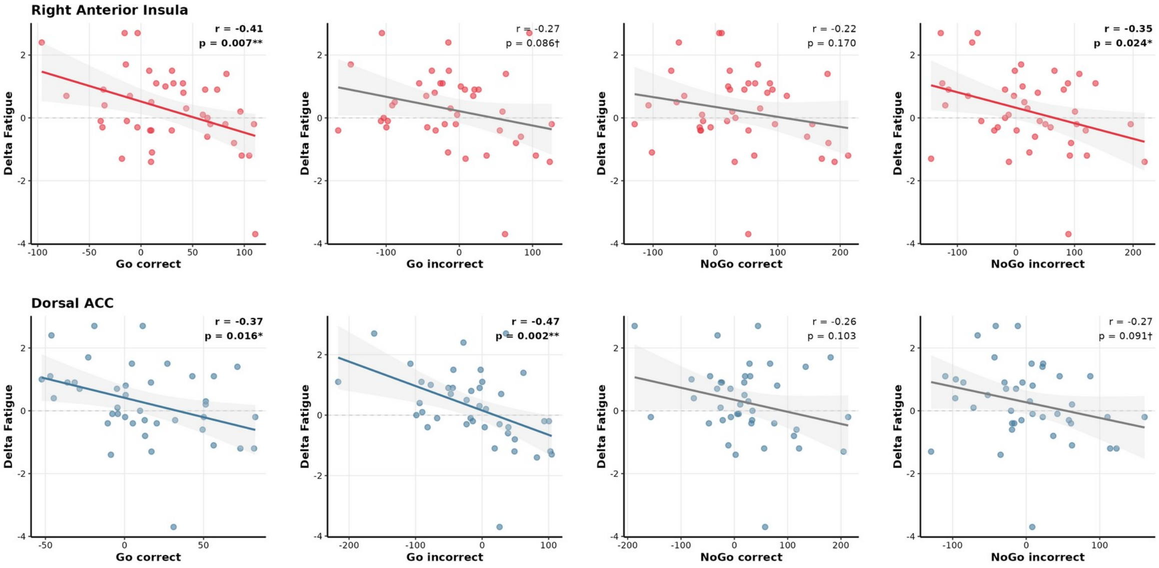

**Supplementary Figure 7.** ROI activation–behaviour associations by trial type: motivation. As Supplementary Figure 5, for force-related change in motivation. After FDR correction, the dorsal ACC associations for correct-Go ($r = 0.50$, $p\_FDR = 0.008$; shown in main Figure 5C) and incorrect-Go ($r = 0.44$, $p\_FDR = 0.015$) trials survived. $N = 41–42$.

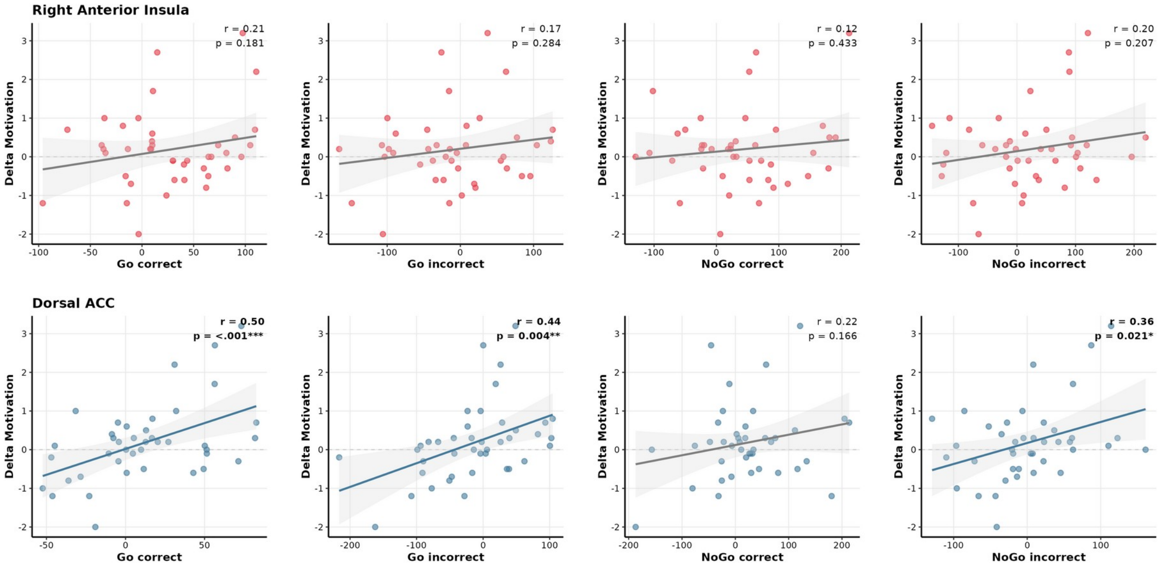

**Supplementary Figure 8.** Neural recruitment was not associated with pain-related changes in reaction time or accuracy. High Force − Low Force ROI activation during correct Go trials plotted against force-related change in (A) reaction time and (B) accuracy, for the right anterior insula (left) and dorsal ACC (right). ROI activation was not associated with the change in reaction time or accuracy in either region (all $p > .10$, all $p\_FDR \geq 0.226$). Points show individual participants; lines show the OLS fit with 95% CI. Outliers ($|z| > 3$) excluded. $N = 41$.

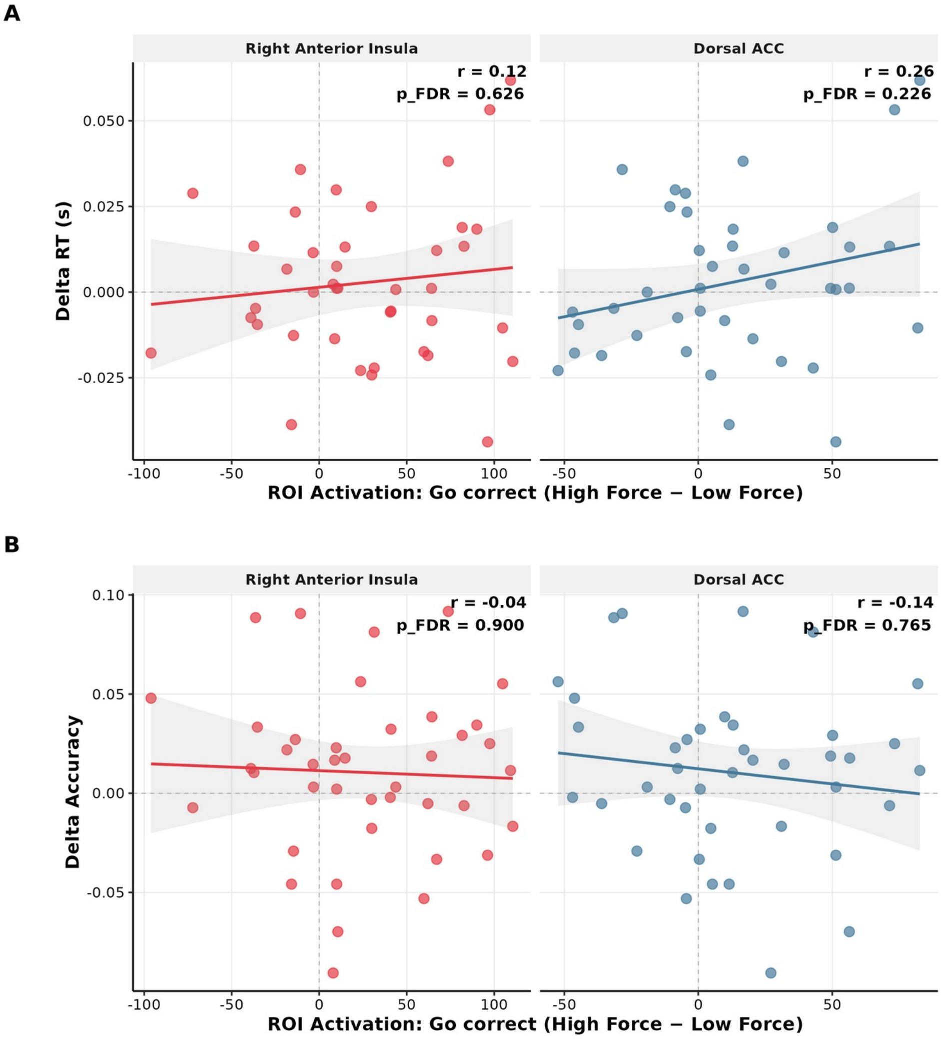

**Supplementary Figure 9.** Preserved performance under pain was not explained by a speed–accuracy trade-off. (A) Block-level accuracy as a function of log median correct-Go reaction time for Low Force (blue) and High Force (red). Slower blocks were more accurate in both conditions; the coupling was somewhat steeper under High Force (interaction $\chi^2(1) = 5.54$, $p = 0.019$, adjusted for time on task; simple slopes 14.8 (Low Force) vs 23.0 (High Force) percentage points per log-unit). (B) Force-related change in median reaction time against force-related change in accuracy; participants who slowed under pain were not more accurate ($r = 0.18$ $[-0.13, 0.45]$, $p = 0.255$). The trial-level relationship between local response speed and No-Go commission errors likewise did not differ between conditions ($\chi^2(1) = 2.21$, $p = 0.137$; Supplementary Table 9). Points show individual blocks (A) or participants (B); lines show per-condition (A) or OLS (B) fits with 95% CI. $N = 43$.

**A**

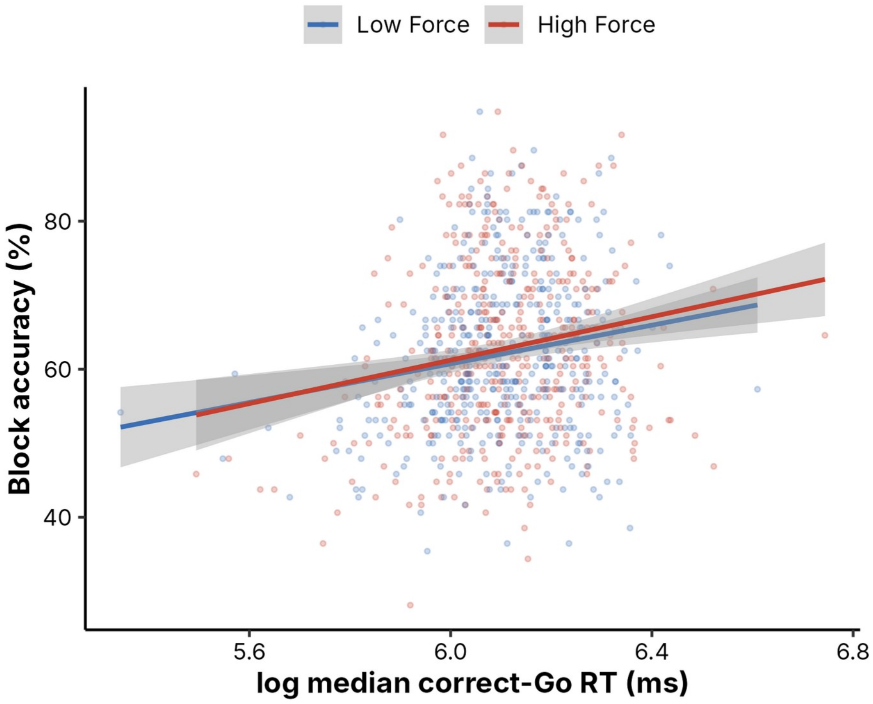



**B**

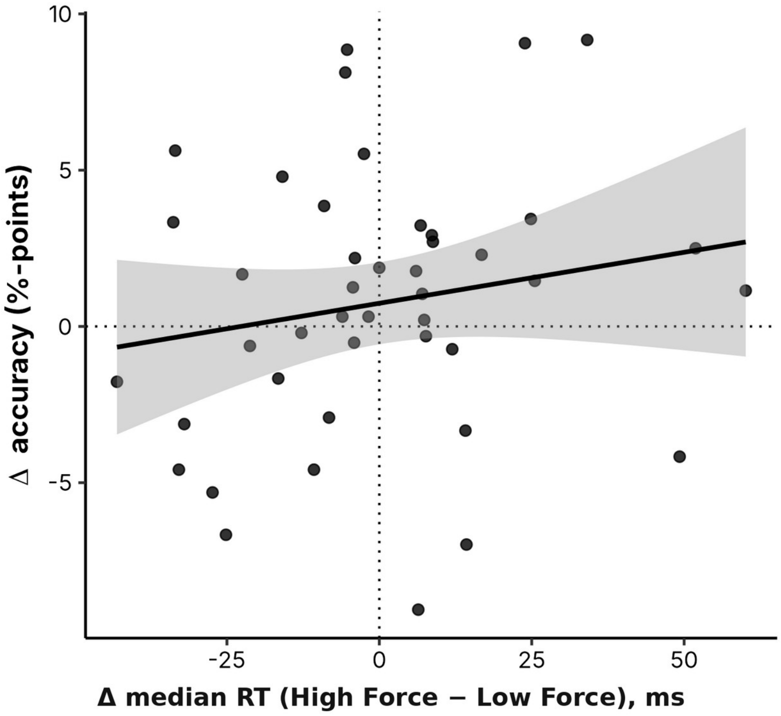
